# Acute suppressive effects of different types of cannabis on human global brain function and connectivity

**DOI:** 10.64898/2026.12.14.773824

**Authors:** Natalie Ertl, E. Mayra Albayrak, Patrik Limani, Allaa Eshak, Danielle Kurtin, Ekaterina Shatalina, Manesh Girn, Sahar Uppal, Tom P. Freeman, Will Lawn, H. Valerie Curran, Matthew B. Wall

**Affiliations:** Perceptive Discovery (London), Burlington Danes Building, Hammersmith Hospital, Du Cane Road, London, UK; Faculty of Medicine, Imperial College London, Hammersmith Hospital, Du Cane Road, London, UK; Institute of Psychiatry, Psychology and Neuroscience, Kings College London, London, UK; Department of Neurology, University of California San Francisco, San Francisco, CA, USA; Clinical Psychopharmacology Unit, University College London, London, UK; Centre for Drug Use Research, University of Bath, Bath, UK; National Addiction Centre, Institute of Psychiatry Psychology and Neuroscience, King’s College London, London, UK

## Abstract

The phenomenological effects of cannabis intoxication overlap with those of classic psychedelics. Global measures of brain function have proved useful in characterising the effects of psychedelics but have generally not been used in cannabis studies. We applied a comprehensive set of analyses of global brain function to resting-state functional Magnetic Resonance Imaging (fMRI) data from a cannabis challenge study, with 48 semi-regular users (1-3 days/week). Participants completed scanning sessions with three different treatment conditions (placebo, THC: 8mg/75kg, THC+CBD: 8mg/75kg THC and 24mg/75kg CBD). Analyses included measures of global functional connectivity, network modularity, within- and between-network connectivity, and cortical gradient analyses. Both cannabis treatments produced robust decreases in global functional connectivity and within-network connectivity, with a concomitant increase in network modularity, and no effect on the other measures. The THC+CBD condition produced stronger and more robust effects than THC alone. Results were unrelated to cannabinoid receptor distributions, subjective effects, or plasma levels of THC. These results stand in opposition to findings with psychedelics, suggesting that cannabis may shift brain function towards a greater segregation of network function. These findings expand our view of the neural effects of cannabinoids and may inform the development of cannabinoid-based therapeutics.

## Introduction

Cannabis is the most widely used drug under international control and is used for its intoxicating properties, with an estimated 52% of people who use cannabis reporting enjoyment of the subjective effects as a motivation for use (Lee et al., 2007). Other main motivations were social conformity, experimentation, enhancement of sociality, boredom, relaxation, and altered perceptions or perspectives (Lee et al., 2007). The phenomenology of cannabis intoxication is complex and can be highly variable. The most widely-used questionnaire measure is the Cannabis Experiences Questionnaire (Barkus et al., 2006), which contains sub-scales related to pleasurable experiences, psychosis-like experiences, and after-effects. Survey data on cannabis users has identified a large list of subjective effects, with the most common being relaxation, happiness/euphoria, distortions of perception (e.g. time perception, and visual/auditory distortions/hallucinations), enhancement of music and creativity, and enhanced sociability (Green et al., 2003). Negative effects reported included anxiety, depression, dizziness, irritability, and paranoia (Green et al., 2003). Controlled studies have highlighted similar effects including euphoria, anxiety, altered perception, psychotic-like symptoms, and impaired performance on cognitive tasks, leading some authors to characterise it as psychotomimetic (D’Souza et al., 2004; Mokrysz et al., 2020).

While clearly distinct, this phenomenology overlaps considerably with the effects of classic psychedelics (e.g. psilocybin, LSD, DMT), particularly in the euphoric and perceptual distortion domains, and psychedelics also have a long history of conceptualisation as psychotomimetics (González-Maeso & Sealfon, 2009). A recent review has highlighted the ‘psychedelic-like’ effects of cannabis, synthesising case studies and other research where study participants have reported psychosis-like experiences, visual hallucinations, dissociative effects, and even mystical experiences (Wolinsky et al., 2024). Other recent survey work has shown that co-use of cannabis with classic psychedelics dose-dependently increases the intensity of mystical-type, ego-dissolution and visual effects of the psychedelic, with higher doses of cannabis also associated with more challenging experiences (Kuc et al., 2022). While the pharmacology of cannabis (Laprairie et al., 2015; Pertwee, 2008; Thomas et al., 2007) is very different to the classic psychedelics (McClure-Begley & Roth, 2022), several other compounds (e.g. ketamine, ibogaine) also produce psychedelic-like or dissociative effects, with diverse pharmacological profiles (Marguilho et al., 2023; Mash, 2023). Cannabis may therefore reasonably be classified alongside these other compounds as an ‘atypical’ or ‘quasi-’ psychedelic (Garcia-Romeu et al., 2016; Szabó et al., 2015).

Findings on the neural effects of acute cannabis intoxication are somewhat mixed. Some resting-state fMRI studies have focused on specific brain systems or networks such as the Default Mode Network (DMN; Bossong et al., 2013) or striato-cortical circuits (Grimm et al., 2018; Wall et al., 2022), whereas others have examined a broader set of networks (e.g. Ertl et al., 2024; Pelgrim et al., 2023; Wall et al., 2019). The most common finding is that cannabis acutely reduces connectivity within these networks, but interpretations are complicated by variations in dosage, drug used, administration methods, and in the MRI methods and analyses. A recent systematic review suggested that reduced connectivity between the nucleus accumbens (NAcc) and cortical areas (parietal regions, insula) was the most consistent finding with THC, also highlighting limited evidence that the co-administration of cannabidiol (CBD; a cannabinoid found in some cannabis products) can mitigate such effects (Lorenzetti et al., 2023). More evidence from a large study with adolescent and adult groups showed evidence of disruptions in both cortical (default mode, executive, salience) and sub-cortical (hippocampal, limbic striatum) networks, with no significant differences between the two age groups, and a further reduction in connectivity with co-administration of CBD (Ertl et al., 2024).

Research with psychedelic compounds has more often focused on whole-brain effects than a subset of brain regions or networks. Studies across psilocybin, LSD, and DMT, have shown psychedelics increase global connectivity and reduce network segregation (Carhart-Harris et al., 2016; Müller et al., 2017; Petri et al., 2014; Preller et al., 2018; Roseman et al., 2014; Timmermann et al., 2023) as well as reducing hierarchical differentiation between unimodal (sensorimotor-specialised) and transmodal (perceptually-abstracted, cognitive) regions (Girn et al., 2022; Timmermann et al., 2023). Clinical data from two separate samples has shown a significant positive correlation between lasting anti-depressant effects with post psilocybin-induced reductions in modularity (the tendency of brain networks to function as independent modules) and global functional connectivity increases (Daws et al., 2022). These brain changes have been replicated in healthy samples (Stoliker et al., 2025) and the effects persist (detectably) for approximately three weeks (Siegel et al., 2024). This suggests that psychedelics produce a destabilisation of typical functional connectivity patterns, and that these effects can be indexed by macro-scale measures such as global functional connectivity, modularity, and within/between-network connectivity (for recent reviews see Erritzoe et al., 2024; McCulloch et al., 2022; Wall et al., 2023; Girn et al. 2023). A recent ‘mega-analysis’ has demonstrated that increased connectivity between unimodal and transmodal networks is a key cross-drug feature for psychedelics, with only weak-to-moderate evidence for decreases in within-network connectivity (Girn et al., 2026).

Such measures of global brain function have generally not been applied to cannabis acute-challenge data, though two recent studies have used a whole-brain or ‘connectome’-like approach. One identified a broad pattern of hypoconnectivity with dorsal attention, limbic, sub-cortical, and cerebellar networks, plus hyperconnectivity between the DMN and ventral attention network, associated with subjective drug effects (Ramaekers et al., 2022). The other showed a complex pattern of increases and decreases in connectivity, with subcortical regions (thalamus, striatum, hippocampus) most prominently showing decreases in connectivity with acute cannabis (relative to placebo; Anderson et al., 2025).

Given the somewhat overlapping phenomenology of classic psychedelics and cannabis, we explored whether acute cannabis intoxication may show convergent patterns of brain effects with psychedelics, as indexed by measures including global functional connectivity, modularity, within/between-network connectivity, and cortical gradient analysis. To test this we used data from the acute-dosing arm of the ‘CannTeen’ study (Lawn et al., 2021), where previous analyses have shown decreases in within-network connectivity in specific networks (Ertl et al., 2024); consistent with some psychedelic studies (e.g. Timmermann et al., 2023). This dataset includes groups of adolescents (16-17 years old) and young adults (26-29 years old) and three different treatment arms: placebo, pure THC cannabis, and THC plus cannabidiol (CBD). Our primary interest here was the effect of cannabis, therefore effects relating to age group are reported in the supplementary material.

## Methods

These data were acquired as part of the acute-challenge arm of the ‘CannTeen’ study, and the full study protocol (Lawn et al., 2021) is available on the open science framework (https://osf.io/z638r/). While not a clinical trial under the definition of the UK MHRA (Medicines and Health Care Products Regulatory Agency), the study was also registered on clinicaltrials.gov (ID=NCT04851392; https://www.clinicaltrials.gov/study/NCT04851392, April 20, 2021). Different analyses using these data have also been previously reported in Ertl et al. (2024).

### Participants

Trial participants were 48 people who currently used cannabis, with semi-regular usage between 0.5 and 3 days per week on average, over the last three months. They were excluded if they reported using any other illicit drugs more than twice per month. There were two groups of 24, one group with 24 young adults (mean age 27.8 years, 12 females), and an equal group of 24 adolescents (mean age 17.2 years, 12 females). For the full recruitment details and inclusion/exclusion criteria see the full study protocol (Lawn et al., 2021). Participants from the Greater London area were recruited through presentations in school assemblies, posters, flyers, and online advertising on Facebook, Instagram, and Gumtree.

### Procedure

Each trial participant completed three dosing and MRI scanning sessions at the Imanova Ltd. (currently trading as ‘Perceptive’) clinical imaging facility at Hammersmith Hospital in West London, between March 2019 and June 2021. The minimum time between testing sessions was three days, the mode was seven days, and the maximum was 51 days. Participants were first asked to confirm no use of alcohol in the previous 24 hours, no use of cannabis or other illegal drugs in the previous 72 hours, which was also assessed using instant saliva drug (Alere DDSV 703 or ALLTEST DSD-867MET/C) and breathalyser (Lion Alcometer 500) tests.

Dried medical-grade cannabis flower was obtained from Bedrocan Ltd. (Netherlands) and imported into the UK under a Schedule 1 Home Office Licence. Three types of cannabis were used to create the formulations for the three drug treatment conditions, matched for overall weight of cannabis and other subjective impressions (e.g. smell, colour). The placebo cannabis condition contained 0mg THC and 0mg CBD. The THC condition contained 0.107mg/kg (8mg THC or 1.6 standard THC units (Freeman & Lorenzetti, 2020, 2021) for a 75kg participant) and 0mg CBD. The THC+CBD condition contained 0.107mg/kg of THC plus 0.32mg/kg (24mg CBD for a 75kg participant). The study was double-blind, and therefore neither the subject nor any of the experimenters present knew what doses/conditions were being administered at any dosing session.

The dosages were administered using a Volcano Medic Vaporizer (Storz and Bickel) set to 210 °C. Participants inhaled two balloons (within 18 minutes, each within nine minutes) with timing monitored by the experimenter. This method of cannabis dosing has been used in previous work and has been shown to be both safe and effective at producing behavioural/subjective and fMRI effects of cannabis (Freeman et al., 2017; Hindocha et al., 2015; Mokrysz et al., 2016). The data described below result from the resting-state fMRI scan which was acquired towards the beginning of the scanning session, approximately 50 minutes after the start of drug administration. Vaporised cannabis pharmacokinetics suggest a relatively fast onset and high levels of subjective effects for 60-90 minutes (Spindle et al., 2018), so the scan was likely close to the time of peak subjective effects.

### MRI data acquisition

A number of scans were acquired for different functional tasks, as well as anatomical and MRS (Magnetic Resonance Spectroscopy) data; these have been (or will be) reported elsewhere (e.g. Skumlien et al., 2023). For the resting-state scans, participants were simply instructed to keep their eyes open for the duration of the scan but could blink as normal.

Data were collected using Siemens Magnetom Verio and Siemens TIM Trio (Erlangen, Germany) scanners, both 3.0T. Acquisition sequences were matched to be identical on both scanners, and these systems have previously been shown to produce comparable results with similar sequences (Demetriou et al., 2018). Of the 48 subjects, 36 were scanned on the Verio and 12 on the Trio, with subjects always completing all three of their testing sessions on the same scanner. T1-weighted structural images were acquired using a Magnetization Prepared Rapid Gradient Echo (MPRAGE) sequence (TR = 2300ms, TE = 2.98ms, flip angle = 9°, parallel imaging acceleration factor = 2), with a spatial resolution of 1mm isotropic. EPI images for the resting-state scan were acquired using a multiband gradient echo Echo-Planar Imaging (EPI) sequence (TR = 1250ms, echo time, TE = 30ms, flip angle = 62°, multiband acceleration factor = 2, GRAPPA = 2, bandwidth = 1906Hz/pixel). Slices were acquired in a 64x64 matrix with in-plane resolution of 3mm x 3mm (FOV=192mm). Slices were also 3mm thick, so voxels were isotropic. The imaging volume consisted of 44 slices with no slice-gap, which was sufficient to cover the entire brain, including the cerebellum. This sequence was based on the Multiband WIP v012b provided by the University of Minnesota (Cauley et al., 2014) and validated by Demetriou et al. (2018); see also Wall (2023). Duration of the resting-state scan was 384 volumes or eight minutes.

### Pre-processing of fMRI data

Broadly the approach to pre-processing and de-noising followed that used in previous work (Comninos et al., 2018; Ertl et al., 2023, 2024; Wall et al., 2019, 2022), with some updates made to the software used for some processes. Initial spatial pre-processing was conducted using fMRIprep (Esteban et al., 2019) version 25.1.4 (see the supplementary material for the full boilerplate text produced by fMRIprep and all details). Briefly, fMRIprep performs sophisticated spatial processing of both the anatomical and functional data, including intensity normalisation, skull-stripping, tissue segmentation (using FSL’s FAST), 3D reconstruction into surface space (Freesurfer) and non-linear normalisation to the MNI152NLin6Asym template space (ANTS), for the anatomical data. For the functional data, head-motion correction was carried out using FSL’s ‘mcflirt’, with framewise displacement (and other) measures calculated, and a number of head-motion, tissue-based, and other derived physiological noise components were extracted. Normalisation/registration to the MNI152NLin6Asym template space was accomplished by first registering the functional data to the anatomical reference image using bbregister (Freesurfer).

The criteria for exclusion for excessive head movement were >0.5mm mean framewise displacement (FD) or >5mm maximum FD, in at least one scan. Two subjects from the adolescent group and one from the adult group exceeded these thresholds, therefore the final analyses reported below includes 45 subjects. Mixed-model 2 (age group) by 3 (drug condition) ANOVAs were conducted on both mean and maximum FD values. None of the main effects or interactions in these analyses were significant (all *p* values >0.27), suggesting that head movement did not differ meaningfully across any of the conditions. See supplementary figure 1 for plots head motion data.

Following the processing with fMRIprep, denoising and filtering operations on the functional data were completed with the AFNI function ‘3dTproject’, which ensured that all regression/filtering operations were completed in a single step. This performed spatial smoothing (Gaussian, FWHM=6mm), bandpass temporal filtering (between 0.01 and 0.1Hz) and confound regression/denoising with 24 head-motion-derived regressors plus regressors derived from the tissue-type segmentation (mean signals from the white matter and cerebrospinal fluid masks) performed by fMRIprep.

### Parcellation analysis

The parcellation analysis used the Schaefer et al. (2018) cortical parcellation atlas (200 region version), and this was supplemented by 14 sub-cortical regions defined using the Harvard-Oxford sub-cortical atlas (Harvard Center for Morphometric Analysis) and 26 cerebellar regions derived from the probabilistic cerebellar atlas (Diedrichsen et al., 2009), to give 240 regions in total. See supplementary figure 2 for images of regions from the three atlases. Time-series from each of the 240 regions were extracted for each subject/scan and then analysed using custom Matlab (Mathworks Ltd.) code, using functions from the brain connectivity toolbox (Rubinov & Sporns, 2010). Connectivity matrices (240x240) were constructed for each participant/scan using the Pearson correlation coefficient, and the measure of global functional connectivity (GFC) was the simple mean of these matrices. The measure of network modularity used the ‘modularity_und’ (modularity, undirected) function from the brain connectivity toolbox. These measures were then analysed using a mixed-effects 3 (drug condition) x 2 (age group) ANOVA.

### Voxelwise analysis

A voxelwise measure of GFC was also computed to supplement the main parcellation analysis and to provide some additional spatial specificity to the results. The denoised functional time series data from each participant/scan was fed into the AFNI ‘3dTcorrMap’ function which correlates each individual voxel with every other voxel in the brain image and outputs the mean values of all the correlations involving each voxel. A grey-matter mask (derived from the MNI152 template) was applied to this analysis to restrict the analysis to grey matter voxels. Statistical modelling was then performed using the general linear model and FSL functions. This used a 2x3 mixed-effects model with one between-group (age group) factor and one within-group (drug treatment condition) factor. F contrasts modelled the main effect of drug treatment, the main effect of age group, and the interaction between the two (cluster-based thresholding, *Z*=2.3, *p* < 0.05, corrected for multiple comparisons).

### Relationship with CB1/CB2 receptor maps

We tested for a spatial association between whole-brain global functional connectivity results and CB1 and CB2 receptor spatial distributions. The CB1 map was derived from positron emission tomography (PET) data and CB2 gene-expression maps were derived from the Allan Human Brain Atlas, as detailed previously (Shatalina et al., 2025). Global functional connectivity (GFC) statistical maps included the main effect of drug, main effect of group, THC > placebo, and THC+CBD > placebo contrasts. Spatial correlations were performed at the parcel level using the 240-region parcellation described above, with one mean value per parcel derived from the receptor and GFC maps. Parcel centroids were calculated in MNI millimetre coordinates, and Euclidean distances between centroids were used to construct the spatial distance matrix required for BrainSMASH (Burt et al., 2020). For each receptor-map and GFC-contrast pair, Spearman correlations were calculated across parcels. Statistical significance was assessed using BrainSMASH spatial-autocorrelation-preserving surrogate maps. For each test, 5000 surrogate receptor maps were generated using the parcel centroid distance matrix, and each surrogate was correlated with the observed GFC contrast map to form a null distribution. Two-sided non-parametric *p* values were calculated as the proportion of surrogate correlations with absolute values greater than or equal to the observed correlation.

### Network-level analyses

To provide network-level measures, a dual-regression (Beckmann et al., 2009) analysis was completed, which used cortical network masks derived from the seven-network definition of Yeo et al. (2011). These constitute the Default Mode Network (DMN), the FrontoParietal network (FP), the Salience network (SAL), the Dorsal Attention Network (DAN), the Limbic network (LIM), the SomatoMotor network (SM), and the Visual network (VIS). Two additional network masks used the sub-cortical and cerebellum atlas regions described above to define a sub-cortical network (SUB) and a cerebellum network (CER), for a total of nine networks. The dual regression produced individualised versions of these nine networks for each participant/scan, and the mean values for each participant/scan within each original network mask were extracted and formed a measure of within-network connectivity, or network integrity. An additional network-level analysis used the voxelwise GFC images (described above) for each participant/scan and extracted the mean value within each network mask to provide a network-level measure of GFC. Both these subject-level measures were then analysed using a mixed-effects 3 (drug condition) x 2 (age group) ANOVA for each network.

Analyses of between-network connectivity were also completed, using the stage-1 (time-series) output of the dual regression procedure for each network and for each group/drug treatment condition. Pair-wise correlation (Pearson) matrices were constructed using custom Matlab code, and these matrices were averaged to produce group/treatment mean matrices for visualisation purposes. Correlation matrices were Fisher-Z transformed for statistical testing, and within-samples t-tests were performed on unique edges for the key comparisons (placebo vs. THC, placebo vs. THC+CBD, THC vs. THC+CBD). To estimate the effect of age while controlling for drug treatment condition a linear model was fit to the Fisher-Z correlations for each edge with the predictors age (adolescent vs adult) and drug (placebo/THC/THC+CBD). Thresholding for all the between-network connectivity analyses used the Benjamini-Hochberg false discovery rate (FDR) correction (Benjamini & Hochberg, 1995) with a value of q < 0.05.

### Cortical gradient analyses

The cortical gradient analyses followed previous work (Girn et al., 2022; Timmermann et al., 2023) using the BrainSpace toolbox (https://github.com/MICA-MNI/BrainSpace; de Wael et al., 2020) and custom MatLab code. The 200 x 200 cortical functional connectivity matrices for each subject from the parcellation analysis described above were used as inputs. This analysis applies a diffusion map embedding algorithm, a non-linear dimensionality reduction technique, to estimate a set of low-dimensional embeddings (gradients) from the high-dimensional input data (connectivity matrices), where each embedding can be thought of as a dimension of covariance in connectivity similarity. Consistent with previous work (Girn et al., 2022; Timmermann et al., 2023), Procrustes rotation was performed to align individual-subject gradients to an all-subjects group average template. This rotation ensures that gradient axes are matched across subject, allowing for group-level statistics. Only the first three gradients were analysed. Measures of the range (maximum – minimum) of gradients for each subject/scan were calculated as a summary measure, and results were visualised on the cortical surface and as distribution plots.

### Correlations across measures

GFC and modularity measures were correlated (Pearson’s) with plasma levels of THC in both the THC and THC+CBD treatments, and with a subjective measure of drug effect (visual analogue scale where subjects rated how much they ‘feel drug effect’).

## Results

There were no interactions with age group in any analyses. In the main text, we present main effects of drug treatment and follow up tests averaged across the full sample. Plots showing age groups separately, and associated statistics can be found in the supplemental material.

### Global functional connectivity and network modularity

Results from the parcellation analyses showed a robust main effect of drug treatment condition on global functional connectivity (F[2,129]=7.39, p=0.0009), and on network modularity (F[2,129]=3.83, p=0.024). Follow-up paired t-tests on the GFC data showed a significant difference in all contrasts (Placebo vs. THC: t[44]=3.46, p=0.0012; Placebo vs. THC+CBD: t[44]=4.48, p<0.0001; THC vs. THC+CBD: t[44]=2.37, p=0.022). For the modularity data there was no significant difference between Placebo and THC (t[44]=1.81, p=0.076), but a significant difference between Placebo and THC+CBD (t[44]=3.85, p=0.0004), and between THC and THC+CBD conditions (t[44]=2.28, p=0.028). The clear trend shown is for the active cannabis conditions to decrease GFC (figure 1A) and to increase network modularity (figure 1B), relative to placebo.

**Figure 1.**
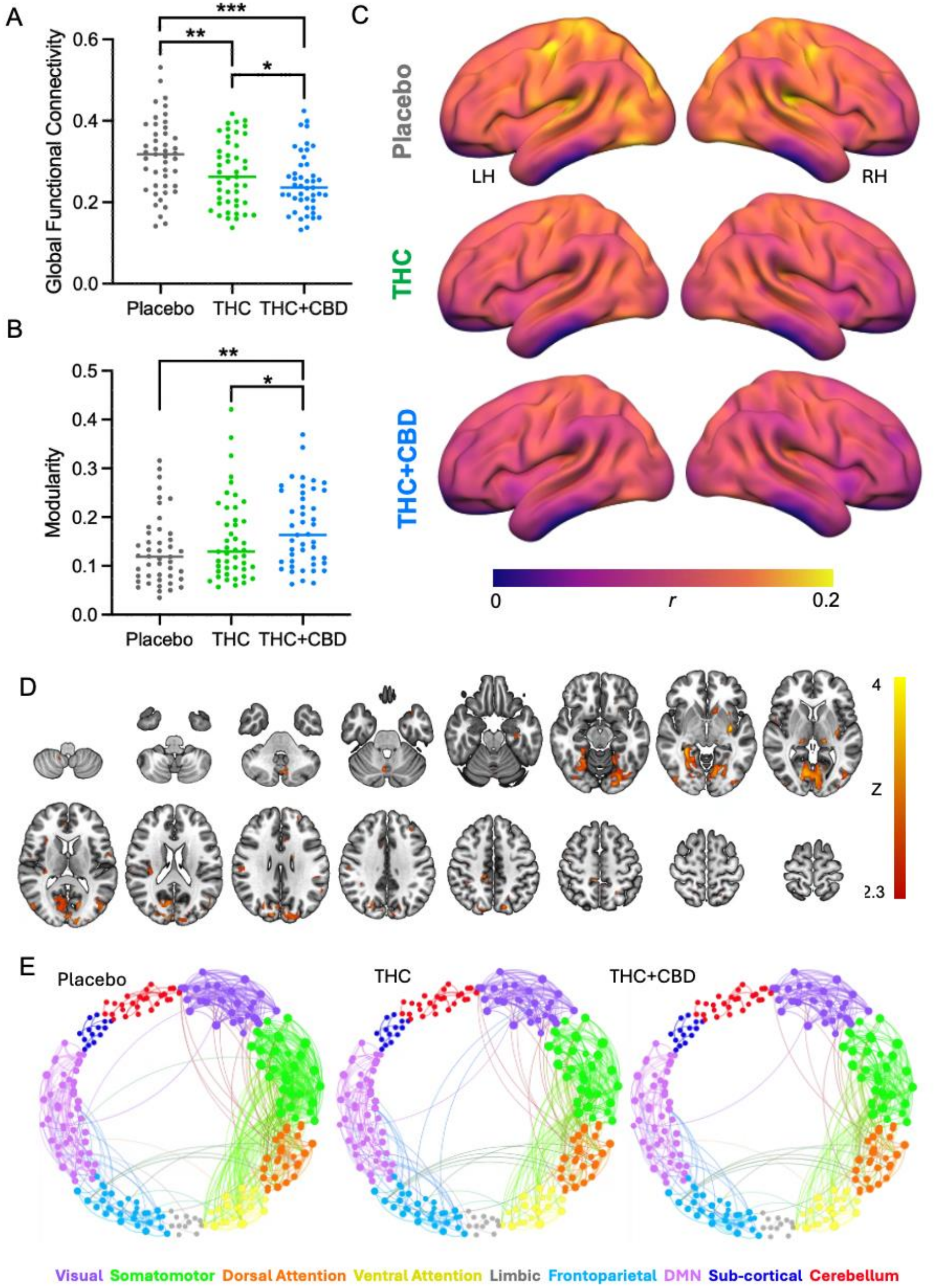
Global functional connectivity (GFC) and modularity results. Panel A: Mean GFC results across the three drug conditions (\**p*=0.022, \*\**p*=0.0012, \*\*\**p*<0.0001). Panel B: Mean network modularity results across the three drug conditions (\**p*= 0.028, \*\**p* = 0.0004). Panel C: Unthresholded GFC maps showing a decrease in connectivity in the two active drug conditions relative to placebo, most markedly in the THC+CBD condition. Panel D: Significant clusters from a voxelwise anlaysis of GFC measures; main effect of drug condition. Panel E: Connectogram/network plots showing overall pattern of functional connectivity between the 240 regions (clustered into nine networks) in the brain parcellation. Edge/connection strength thresholded at r=0.6, and node size scaled with connection density. Reduced density/strength of connectivity and sparser connections can be clearly seen in the two cannabis conditions relative to placebo, particularly in the somatomotor (green), visual (purple) and default mode (pink) networks. Images produced with Gephi software (v. 0.10.1). See supplementary figure 6 for an alternative layout of these data.

Mean unthresholded maps of GFC from the voxelwise analyses are shown in figure 1C. These are consistent with the parcellation results and also show a reduction in the GFC measure with active drug administration (Placebo > THC > THC+CBD). Statistical analysis of GFC images from the voxelwise data (figure 1D), show a large set of clusters in the ventral occipital lobe and primary visual areas, with other smaller clusters in the cortex (motor cortex, insula, ventral frontal lobe) and the striatum (caudate, putamen). The drug treatment effect was driven by higher values in the placebo condition, relative to the other two conditions (supplementary figure 5). See supplementary figures 3-6 for further results.

### Relationship to cannabinoid receptor distributions

Spatial correlations were conducted which compared group-level global functional connectivity maps with CB1 and CB2 receptor distribution maps (derived from PET and gene expression data, respectively). These analyses showed no significant relationships between receptor distributions and any of the key comparisons between drug conditions (all Spearman’s r values <+/-0.1, all p values >0.5). See supplementary figure 7 for receptor maps and plots of these results.

### Network-level analyses

Analyses of drug treatment conditions showed significant results for the Somatomotor (F[2,132]=3.19, p=0.044), Dorsal attention (F[2,132]=6.09, p=0.003), Ventral attention (F[2,132]=4.13, p=0.018), Limbic (F[2,132]=3.17, p=0.045), and Frontoparietal (F[2,132]=4.05, p=0.019) networks. The Visual, Default mode, Sub-cortical, and Cerebellum networks were not significant in these analyses. However, follow-up paired t-tests confirmed significant effects in specific contrasts in every network, particularly between the placebo and THC+CBD conditions (see figure 3). See the supplementary material for full tables of statistical results for these tests and results incorporating the age group factor.

**Figure 3.**
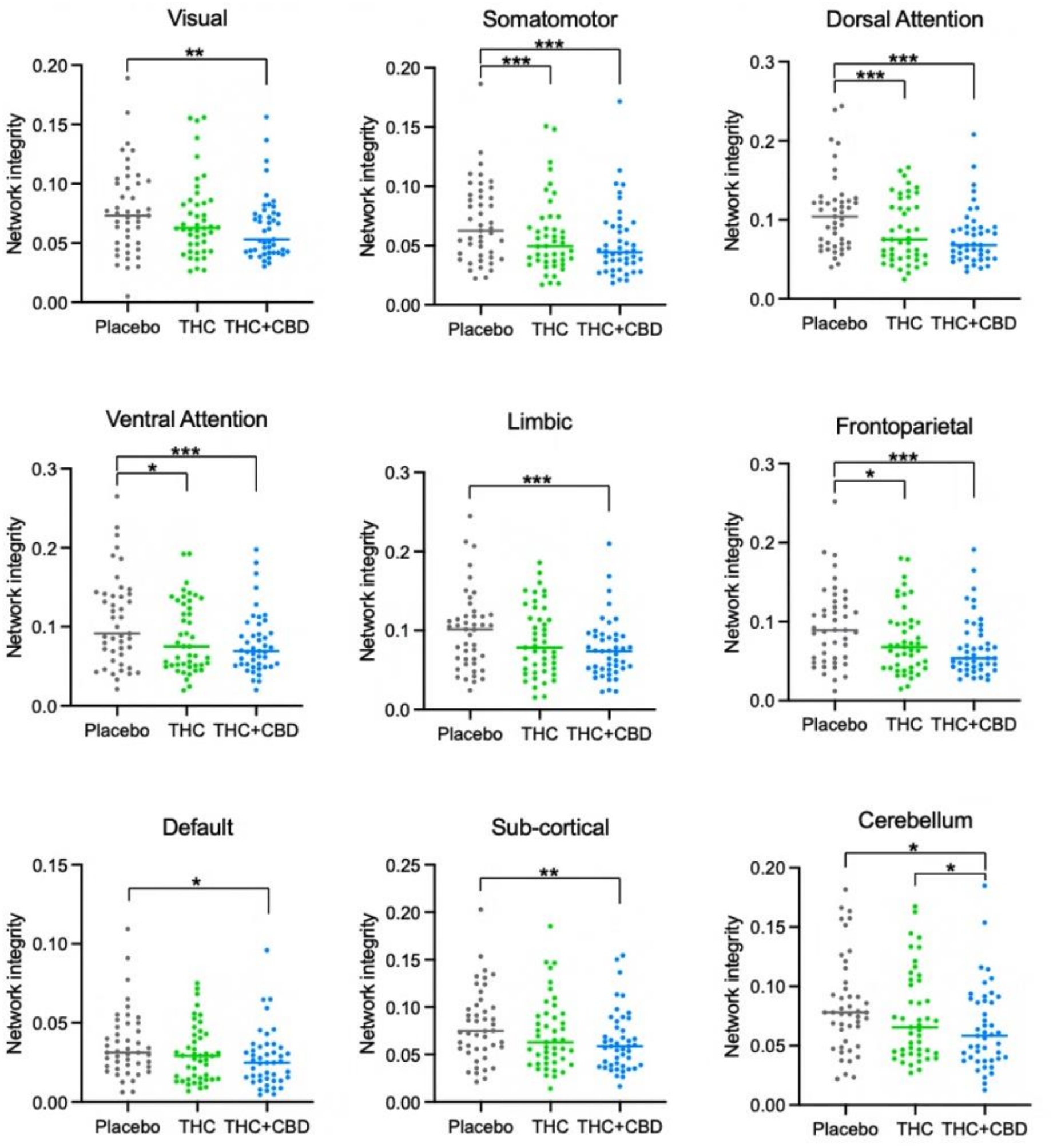
Network-level effects of cannabis drug treatment on network integrity (within-network functional connectivity). All networks show a decrease in network integrity with the strongest effects in the somatomotor and dorsal attention networks, and the weakest in the default mode network and cerebellum. Results from a paired *t* tests between conditions are indicated by: *p<0.05, **p<0.005, ***p<0.0005.

### Between-network connectivity

There were no significant effects of either cannabis treatment condition on between-network connectivity, relative to placebo or between the two active drug treatments (see figure 4). See supplementary material for mean between network connectivity (supplementary figure 8) and age effects (supplementary figures 9-10).

**Figure 4.**
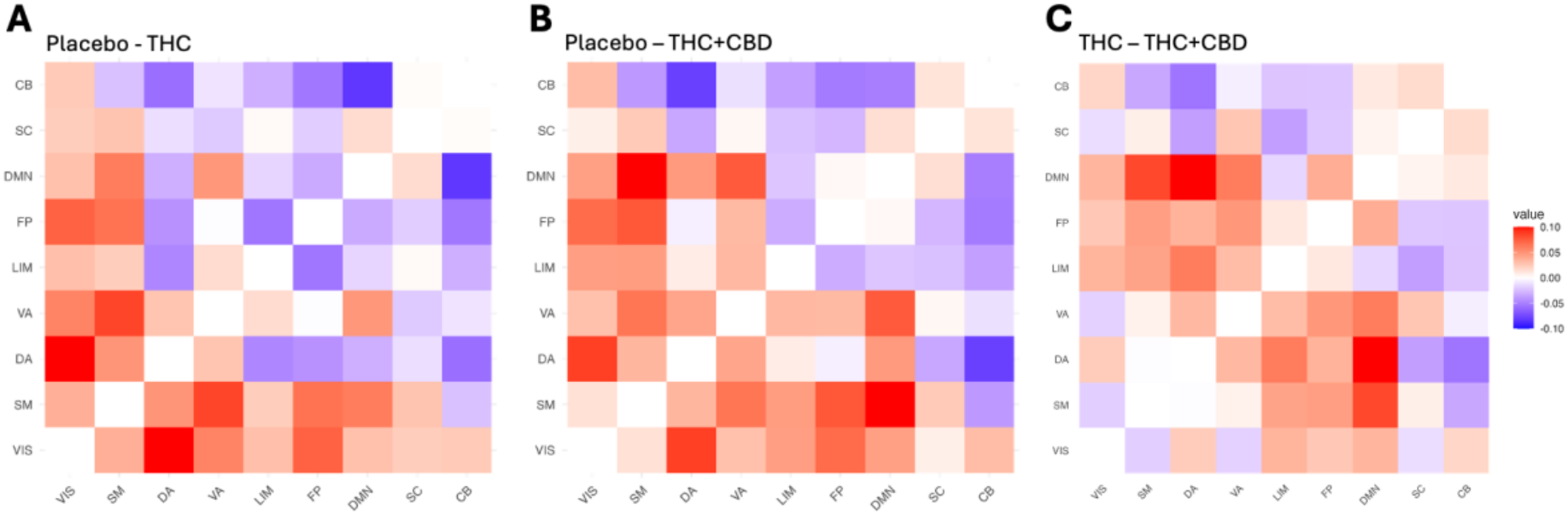
Matrices of between-network connectivity effects for key comparisons: Placebo vs. THC (A), Placebo vs. THC+CBD (B), and THC vs. THC+CBD (C). There were no significant effects with FDR-corrected alpha thresholds. Vis = visual network, SM = Somatomotor network, DA = Dorsal attention network, VA = Ventral attention network, LIM = Limbic network, FP = Frontoparietal network, DMN = Default mode network, SC = Sub-cortical network, CB = Cerebellum network.

### Effects on cortical gradients

Results of the cortical gradient analyses showed no significant effects or interactions for all three gradients, with only the second gradient showing a marginal effect for the drug condition factor (F[2,86]=2.78, *p*=0.068). Results from the principal (unimodal-transmodal) gradient are shown below in figure 5, and full results from all three gradients across all conditions are provided in the supplementary material (figures 11-16).

**Figure 5.**
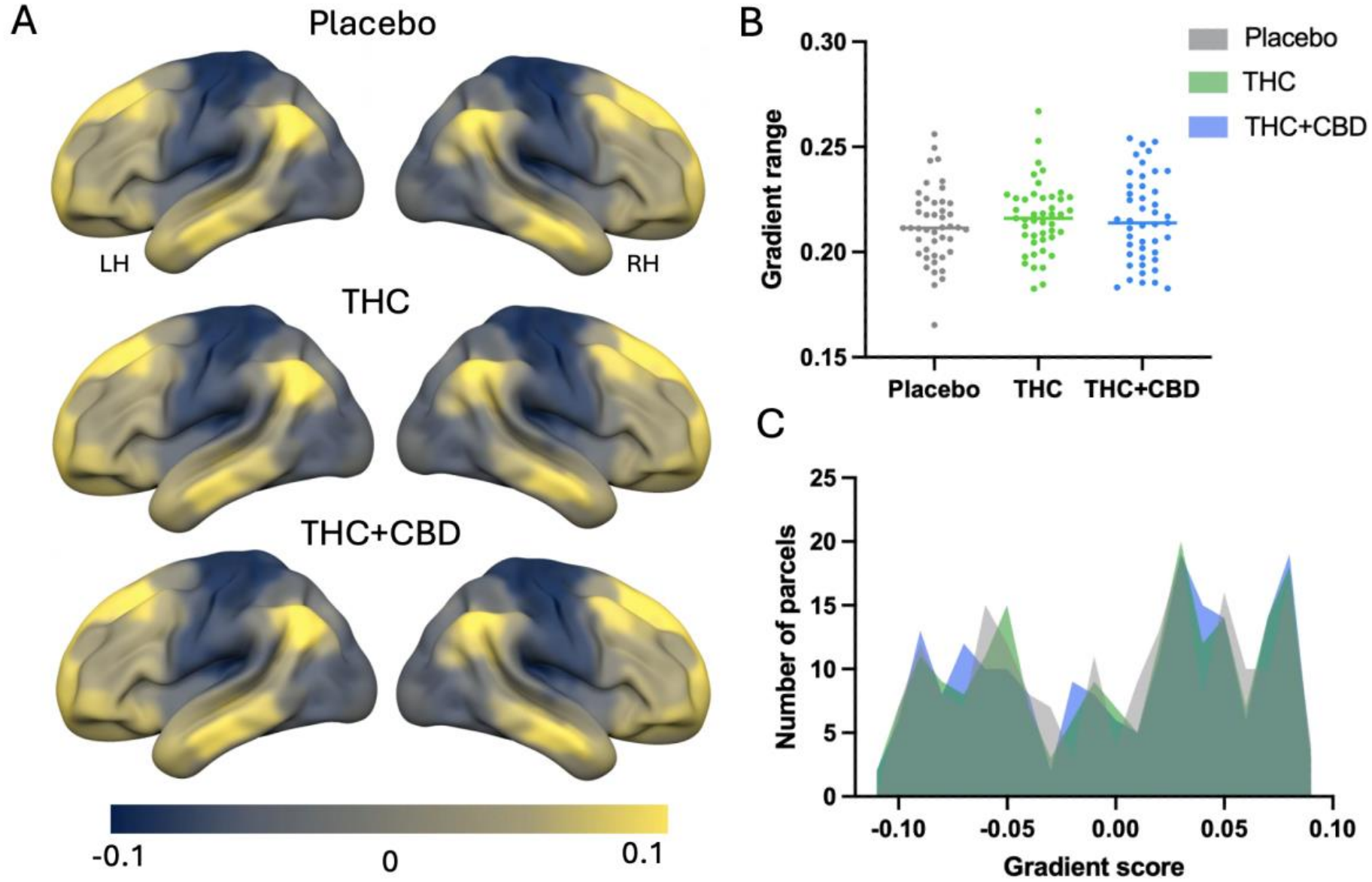
Results of cortical gradient analyses for the principal (unimodal-transmodal) gradient. A: Unthresholded gradient maps showing results in the three drug conditions (averaged across age groups); more blue denotes unimodal regions, more yellow denotes transmodal regions. B: Plot of the range of the values in the principal gradient analysis. C: Frequency distribution plot of the gradient score across the 200 parcels in the Schaefer et al. (2018) 200-region cortical parcellation.

### Correlations across measures

Correlations between brain-derived measures (GFC, and modularity) and PK/PD measures, (plasma THC levels, and subjective drug effects) were all non-significant, in both active drug treatments (all *r* values <0.3, all *p* values >0.07). See supplementary tables 4 and 5 for detailed correlation results.

## Discussion

This study employed several measures of global brain connectivity and found that the effects of acute cannabis differ markedly from those seen with classic psychedelics. Most strikingly, cannabis produced a significant decrease in global functional brain connectivity and an increase in network modularity. Cannabis also produced decreases in within-network connectivity across every network, combined with little apparent effect on between-network connectivity, and no clear effect on cortical gradient measures. In general, all these effects were more pronounced in the THC+CBD condition relative to the THC condition. There were also no meaningful interaction effects involving treatment condition and age group, suggesting that cannabis’ effects on these measures are similar in adolescents and adults.

These results are consistent with previous work showing that acute effects of cannabis on network connectivity are generally suppressive or disruptive in nature. Previous spatially-constrained studies have generally shown such effects for cortical networks (Anderson et al., 2025; Lorenzetti et al., 2023; Pelgrim et al., 2023; Wall et al., 2019) and for striato-cortical connectivity (Wall et al., 2022). Here we have expanded on prior work by showing that this is essentially a brain-wide result, with suppressive effects on within-network connectivity to a greater or lesser extent in every network examined. This is also consistent with one previous report which took a whole-brain approach (though with somewhat different methodology) to examine the effects of THC, and also concluded that the overall effect was a general decrease in intrinsic functional connectivity within networks (Anderson et al., 2025). That the addition of CBD led to stronger effects is also consistent with our previous work on this cohort (Ertl et al., 2024; Skumlien et al., 2023). A further study that used 7-Tesla fMRI identified a broad pattern of hypoconnectivity involving the dorsal attention, limbic, sub-cortical and cerebellum networks, but also found specific hyperconnectivity between the default mode and ventral attention networks that was associated with the subjective feeling of being ‘high’ (Ramaekers et al., 2022). In contrast, here we show no clear relationship with either plasma levels of THC or subjective effects.

It may be instructive to compare these results to those which have used similar methods to examine other consciousness-altering compounds, such as classic psychedelics. From the viewpoint of the entropic brain hypothesis (Carhart-Harris et al., 2014) psychedelics exert their characteristic effects on conscious experience by an increase in neural entropy and an expanded repertoire of brain states. Experimentally this is reflected by an increase in between-network connectivity (Petri et al., 2014; Roseman et al., 2014; Timmermann et al., 2023), an overall shift towards higher global connectivity and reduced modularity (Daws et al., 2022; Petri et al., 2014; Tagliazucchi et al., 2016), and a flattening of cortical gradients (Girn et al., 2022). Individual studies have reported decreases in within-network connectivity but a recent mega-analysis has suggested that these effects may be only weak-to-moderate, and focused on specific networks (Girn et al., 2026). Both the entropic brain hypothesis and thalamic gating hypotheses (Müller et al., 2017) propose that the psychedelic state is characterised by an increased influence of bottom-up sensory information and a relaxation of priors and top-down influences (Carhart-Harris & Friston, 2019). In the present results, cannabis appears to produce a robust and significant brain-wide decrease in within-network connectivity, but with no concomitant between-network effects. This may represent a bias toward a more constrained and modular whole-brain configuration; essentially the opposite effect to classic psychedelics (e.g. Preller et al., 2018; Tagliazucchi et al., 2016; Timmermann et al., 2023). This suggests that, while psychedelics may expand the repertoire of conscious states, cannabinoids may narrow, or perhaps bias it, by shifting the brain networks towards greater segregation along a segregation-integration axis.

Psychedelics are being increasingly investigated as therapeutics for a number of psychiatric disorders (Heifets & Olson, 2023; Nutt & Carhart-Harris, 2021) and their effects on brain function are hypothesised to be a key part of the therapeutic mechanism (Carhart-Harris, 2019; Nutt et al., 2022). In one recent view, psychedelics may allow patients to escape highly entrenched or ‘canalized’ pathological cognitions and behaviour, and enable a recalibration of a patient’s psychology towards a healthier state-space (Carhart-Harris et al., 2023). This framework, combined with the present results, may also have some implications for cannabinoid-based therapeutics. For example, pharmacological explanations for the effectiveness of cannabinoids in chronic pain (Khan et al., 2025) might now be supplemented by a systems-level hypothesis that cannabinoids may reduce connectivity across the brain’s widely-distributed pain network (Tracey, 2005; Wager et al., 2013). In the case of PTSD, patients show increased network integration (Rangaprakash et al., 2019), which may be related to dissociative symptoms (Lebois et al., 2021). Cannabis use (either prescribed, or illicit) is relatively common in PTSD sufferers and may have some useful therapeutic effects (Orsolini et al., 2019; Rehman et al., 2021; Wilson et al., 2026); cannabis may therefore be alleviating symptoms (dissociation, hyperreactivity) by correcting the dysfunctional network integration.

This study had a number of strengths, including a relatively large sample size for an acute challenge pharmacological fMRI study, equal-size, well-matched groups, and a good placebo control condition, matched for sensory characteristics. One compromise in the study design was excluding subjects from the adult group if they had a history of cannabis use before the age of 18. This decision was intimately related to the study aims (to compare adult and adolescent users), but the consequence of this is that the two groups differed in age of onset of cannabis use. Clearly, subjects who began using cannabis in their adolescent years may represent a somewhat different cohort than those who first began using in their 20s. The age range in the adult group (26-29) was also somewhat restricted to provide a comparably tight range to the adolescent group (16-17) however this means that our results may not be generalisable to older users. Consistent with previous reports from this cohort (Ertl et al., 2024; Lawn et al., 2023; Skumlien et al., 2023) we did not find that CBD ameliorated or opposed THC’s disruptive effects on brain networks (as suggested in e.g. Gunasekera et al., 2020; MacNicol et al., 2025; Wall et al., 2019). In fact, THC+CBD produced noticeably more robust effects relative to placebo than THC alone. This may be due to a complex pharmacokinetic interaction whereby the presence of CBD significantly increased circulating levels of THC (Hall et al., 2026).

We have presented the first set of comprehensive results testing the effects of two different types of cannabis using global measures of brain function (global functional connectivity, modularity, within-network integrity, cortical gradient analysis), in adult and adolescent groups. Results indicate that cannabis produces a decrease in global functional connectivity and network integrity, with a concomitant increase in modularity, and no effect on cortical gradient measures. These findings stand in stark opposition to those found in studies using similar measures with classic psychedelics (Preller et al., 2018; Tagliazucchi et al., 2016; Timmermann et al., 2023), and may have important implications for the further development of cannabinoid-based therapeutics.

