## Supplementary for "Acute suppressive effects of different types of cannabis on human global brain function and connectivity"

**Supplementary Material**

**Supplementary Methods**

Boilerplate text produced by fMRIprep version 25.1.4:

Results included in this manuscript come from preprocessing performed using fMRIPrep 25.1.4 (Esteban et al. (2019); Esteban et al. (2018); RRID:SCR_016216), which is based on Nipype 1.10.0 (K. Gorgolewski et al. (2011); K. J. Gorgolewski et al. (2018); RRID:SCR_002502).

**Anatomical data preprocessing**

A total of 3 T1-weighted (T1w) images were found within the input BIDS dataset. Each T1w image was corrected for intensity non-uniformity (INU) with N4BiasFieldCorrection (Tustison et al. 2010), distributed with ANTs 2.6.2 (Avants et al. 2008, RRID:SCR_004757). The T1w-reference was then skull-stripped with a Nipype implementation of the antsBrainExtraction.sh workflow (from ANTs), using OASIS30ANTs as target template. Brain tissue segmentation of cerebrospinal fluid (CSF), white-matter (WM) and gray-matter (GM) was performed on the brain-extracted T1w using fast (FSL (version unknown), RRID:SCR_002823, Zhang, Brady, and Smith 2001). An anatomical T1w-reference map was computed after registration of 3 <module ‘nipype.interfaces.image’ from ‘/opt/conda/envs/fmriprep/lib/python3.12/site-packages/nipype/interfaces/image.py’> images (after INU-correction) using mri_robust_template (FreeSurfer 7.3.2, Reuter, Rosas, and Fischl 2010). Brain surfaces were reconstructed using recon-all (FreeSurfer 7.3.2, RRID:SCR_001847, Dale, Fischl, and Sereno 1999), and the brain mask estimated previously was refined with a custom variation of the method to reconcile ANTs-derived and FreeSurfer-derived segmentations of the cortical gray-matter of Mindboggle (RRID:SCR_002438, Klein et al. 2017). Volume-based spatial normalization to two standard spaces (MNI152NLin6Asym, MNI152NLin2009cAsym) was performed through nonlinear registration with antsRegistration (ANTs 2.6.2), using brain-extracted versions of both T1w reference and the T1w template. The following templates were were selected for spatial normalization and accessed with TemplateFlow (24.2.2, Ciric et al. 2022): FSL’s MNI ICBM 152 non-linear 6th Generation Asymmetric Average Brain Stereotaxic Registration Model [Evans et al. (2012), RRID:SCR_002823; TemplateFlow ID: MNI152NLin6Asym], ICBM 152 Nonlinear Asymmetrical template version 2009c [Fonov et al. (2009), RRID:SCR_008796; TemplateFlow ID: MNI152NLin2009cAsym].

**Functional data preprocessing**

For each of the 3 BOLD runs found per subject (across all tasks and sessions), the following preprocessing was performed. First, a reference volume was generated, using a custom methodology of fMRIPrep, for use in head motion correction. Head-motion parameters with respect to the BOLD reference (transformation matrices, and six corresponding rotation and translation parameters) are estimated before any spatiotemporal filtering using mcflirt (FSL , Jenkinson et al. 2002). The BOLD reference was then co-registered to the T1w reference using bbregister (FreeSurfer) which implements boundary-based registration (Greve and Fischl 2009). Co-registration was configured with six degrees of freedom. Several confounding time-series were calculated based on the preprocessed BOLD: framewise displacement (FD), DVARS and three region-wise global signals. FD was computed using two formulations following Power (absolute sum of relative motions, Power et al. (2014)) and Jenkinson (relative root mean square displacement between affines, Jenkinson et al. (2002)). FD and DVARS are calculated for each functional run, both using their implementations in Nipype (following the definitions by Power et al. 2014). The three global signals are extracted within the CSF, the WM, and the whole-brain masks. Additionally, a set of physiological regressors were extracted to allow for component-based noise correction (CompCor, Behzadi et al. 2007). Principal components are estimated after high-pass filtering the preprocessed BOLD time-series (using a discrete cosine filter with 128s cut-off) for the two CompCor variants: temporal (tCompCor) and anatomical (aCompCor). tCompCor components are then calculated from the top 2% variable voxels within the brain mask. For aCompCor, three probabilistic masks (CSF, WM and combined CSF+WM) are generated in anatomical space. The implementation differs from that of Behzadi et al. in that instead of eroding the masks by 2 pixels on BOLD space, a mask of pixels that likely contain a volume fraction of GM is subtracted from the aCompCor masks. This mask is obtained by dilating a GM mask extracted from the FreeSurfer’s aseg segmentation, and it ensures components are not extracted from voxels containing a minimal fraction of GM. Finally, these masks are resampled into BOLD space and binarized by thresholding at 0.99 (as in the original implementation). Components are also calculated separately within the WM and CSF masks. For each CompCor decomposition, the k components with the largest singular values are retained, such that the retained components’ time series are sufficient to explain 50 percent of variance across the nuisance mask (CSF, WM, combined, or temporal). The remaining components are dropped from consideration. The head-motion estimates calculated in the correction step were also placed within the corresponding confounds file. The confound time series derived from head motion estimates and global signals were expanded with the inclusion of temporal derivatives and quadratic terms for each (Satterthwaite et al. 2013). Frames that exceeded a threshold of 0.5 mm FD or 1.5 standardized DVARS were annotated as motion outliers. Additional nuisance timeseries are calculated by means of principal components analysis of the signal found within a thin band (crown) of voxels around the edge of the brain, as proposed by (Patriat, Reynolds, and Birn 2017). All resamplings can be performed with a single interpolation step by composing all the pertinent transformations (i.e. head-motion transform matrices, susceptibility distortion correction when available, and co-registrations to anatomical and output spaces). Gridded (volumetric) resamplings were performed using nitransforms, configured with cubic B-spline interpolation.

Many internal operations of fMRIPrep use Nilearn 0.11.1 (Abraham et al. 2014, RRID:SCR_001362), mostly within the functional processing workflow. For more details of the pipeline, see the section corresponding to workflows in fMRIPrep’s documentation.

**Copyright Waiver**

The above boilerplate text was automatically generated by fMRIPrep with the express intention that users should copy and paste this text into their manuscripts unchanged. It is released under the CC0 license.

**Supplementary Results**

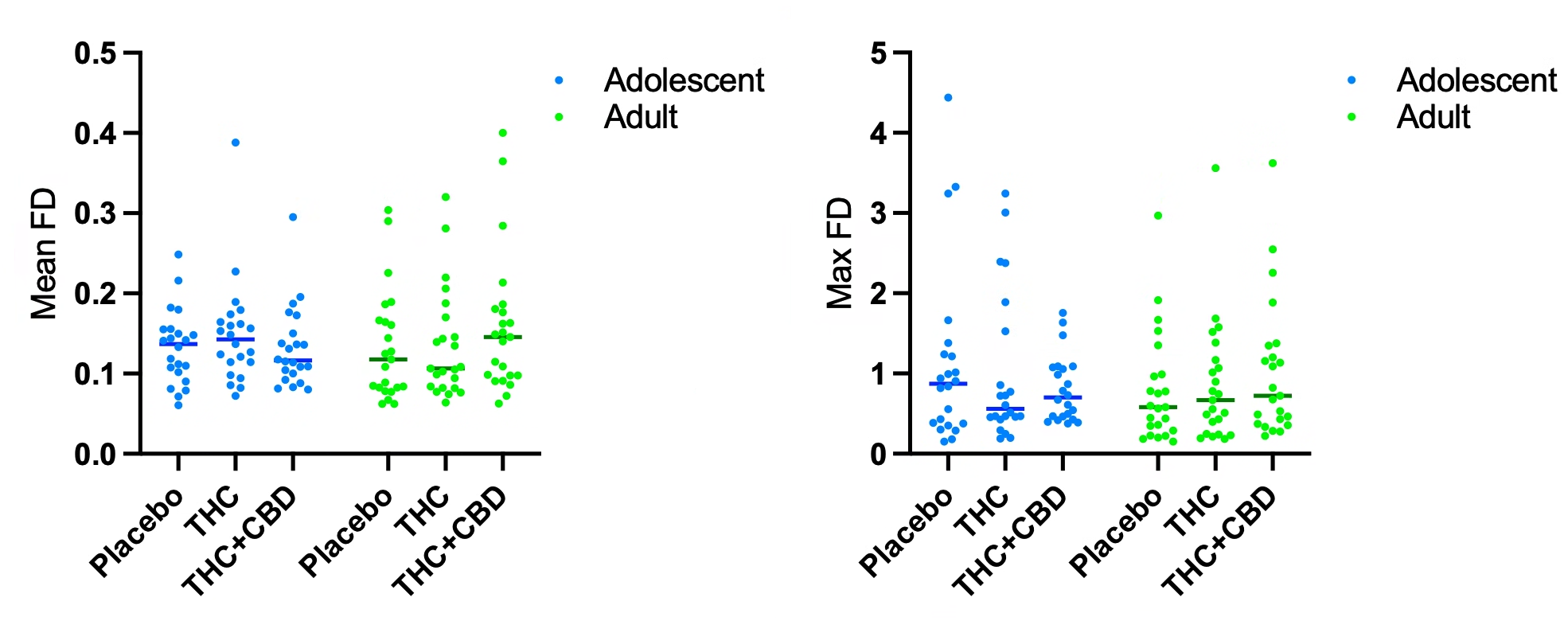

Supplementary figure 1. Plots of head movement parameters, after excluding three subjects for excessive head movement. Left = mean framewise displacement, right = maximum framewise displacement.

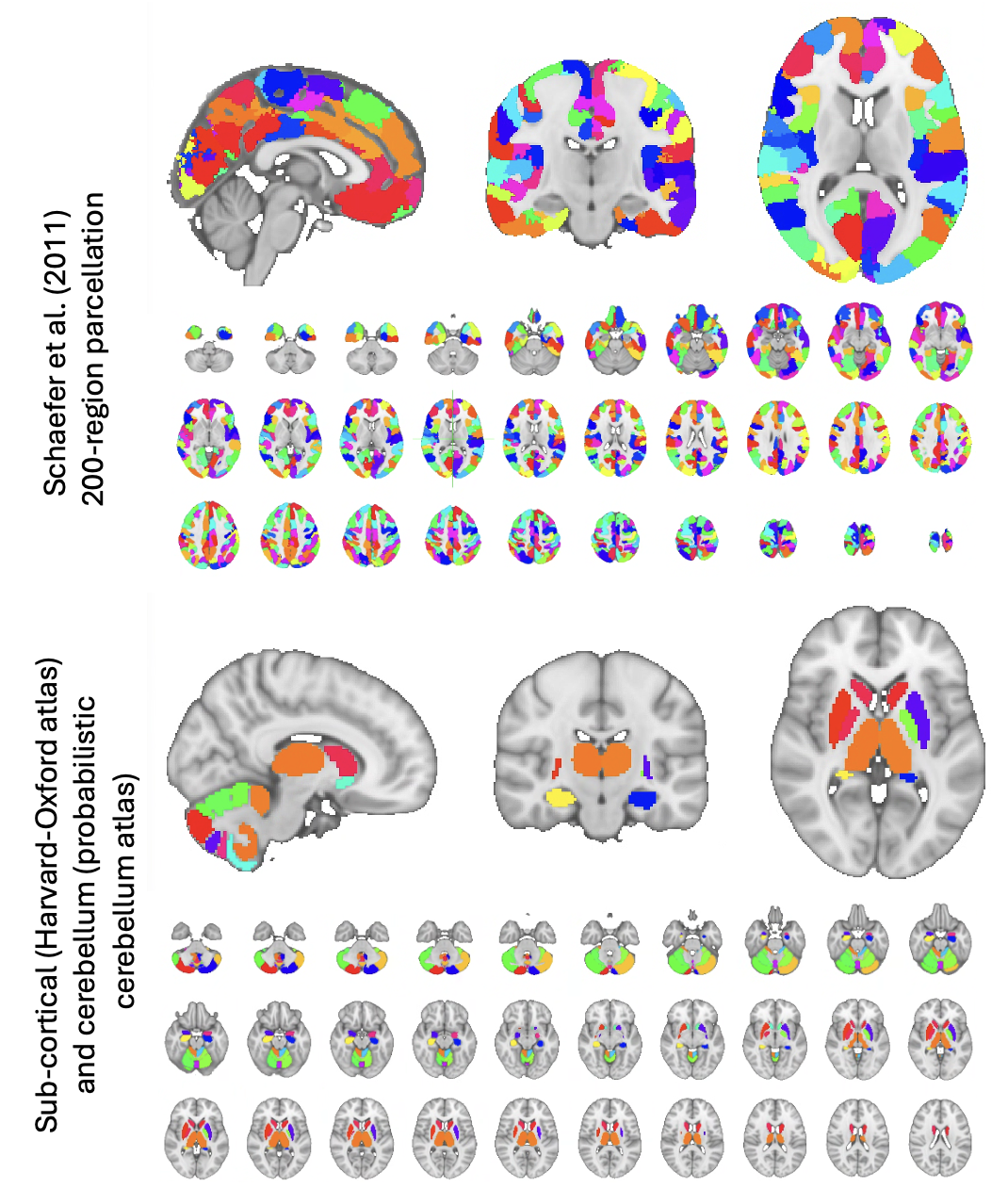

Supplementary figure 2. Cortical (top) and sub-cortical/cerebellum (bottom) regions used in the parcellation analyses.

*Global functional connectivity and network modularity: Age group and interaction effects*

Global functional connectivity analysis showed a non-significant effect of age group (F [1,129]=3.45, p=0.065) and non-significant interaction (F[2,129]=0.060, p=0.94). Whereas the modularity analysis showed a significant effect of age group (F[1,129]=7.94, p=0.0056), but also no significant interaction (F[2,129]=0.17, p=0.84) supplementary figure 3).

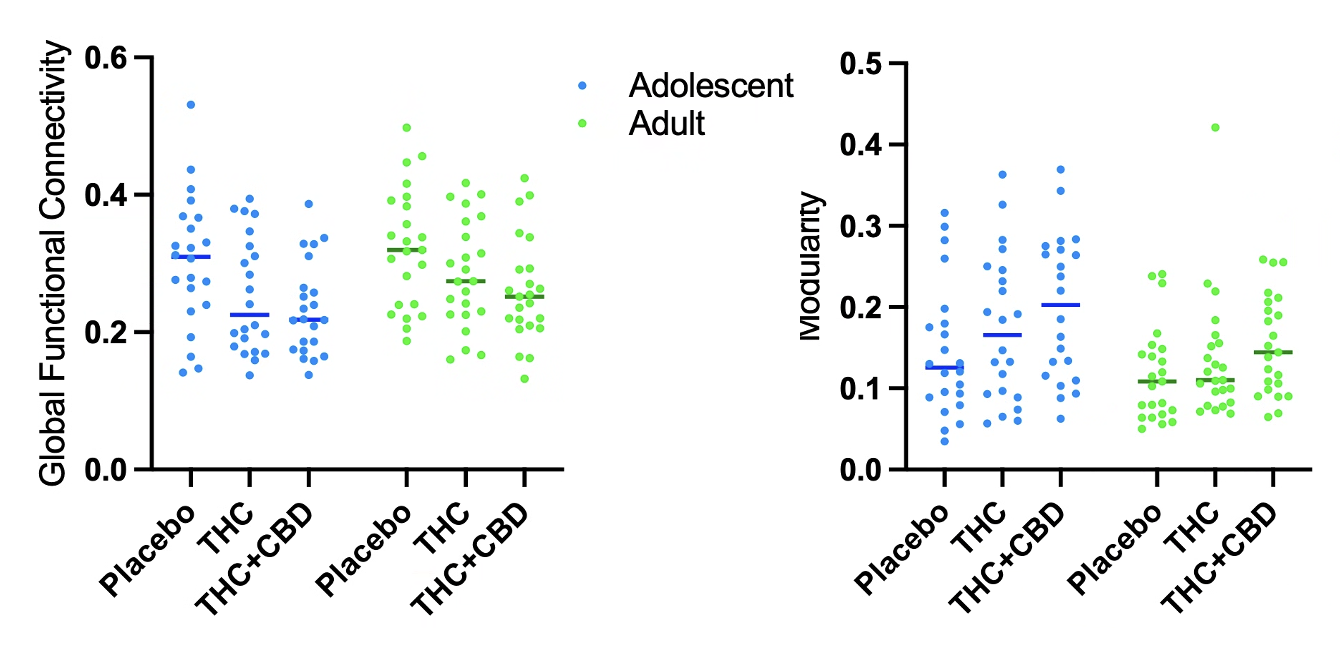

Supplementary figure 3. Global functional connectivity and modularity results split by age group.

In the statistical analysis of GFC images from the voxelwise data, there were a number of clusters which were significantly different between the age groups shown in supplementary figure 4 (age main effect). These included clusters in the cerebellum, motor cortex and superior frontal gyrus. Data extracted from these clusters showed that the age main effect was driven by higher GFC values in adults compared to adolescents, supplementary figure 5.

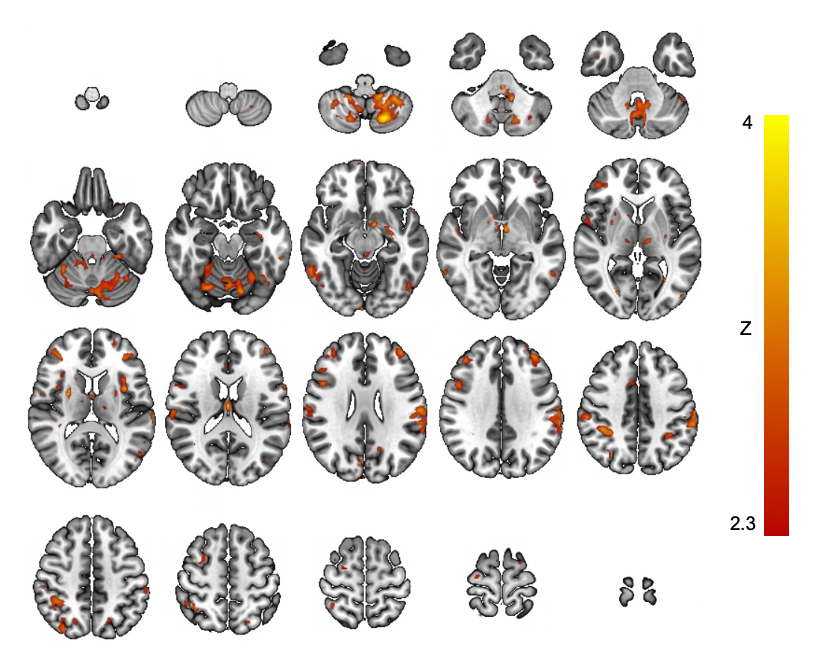

Supplementary figure 4. Significant clusters from a voxelwise analysis of GFC measures; main effect of age group.

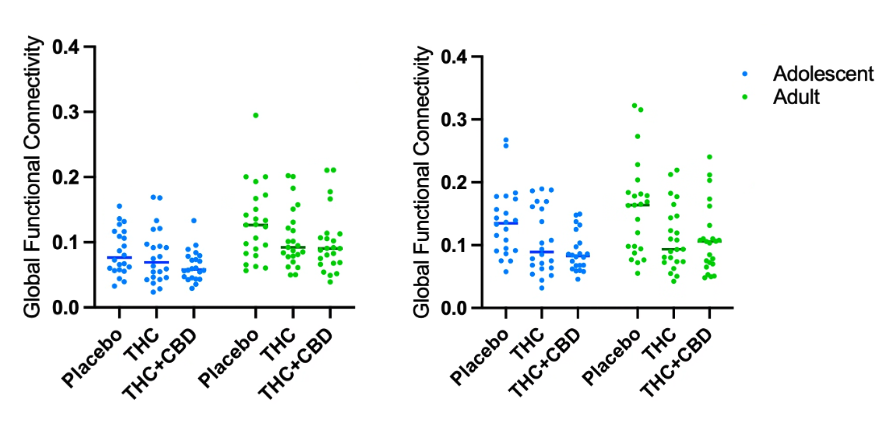

Supplementary figure 5. Plots of data from the significant clusters in the voxelwise analysis of GFC (figure 1, panel D in main paper, and supplementary figure 4). Age main effect in the left panel, drug treatment main effect in the right panel.

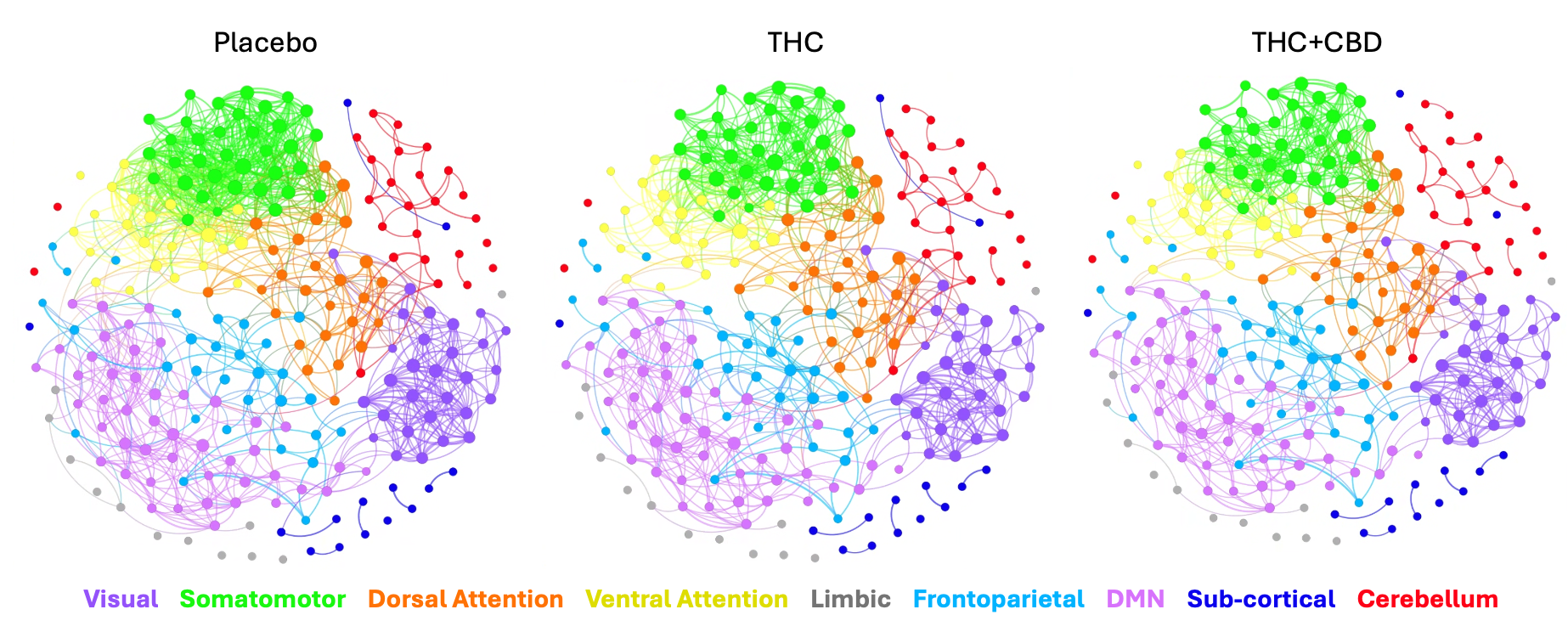

Supplementary figure 6. Alternative layout for the connectogram/network plots showing overall pattern of functional connectivity between the 240 regions (clustered into nine networks) in the brain parcellation. Edge/connection strength thresholded at r=0.6, and node size scaled with connection density. Reduced density/strength of connectivity and sparser connections can be clearly seen in the two cannabis conditions relative to placebo, particularly in the somatomotor (green), visual (purple) and default mode (pink) networks. Images produced with Gephi software (v. 0.10.1) using a Fruchtermann-Reingold algorithm for the node placement and clustering.

*Relationship with CB1/CB2 receptor maps*

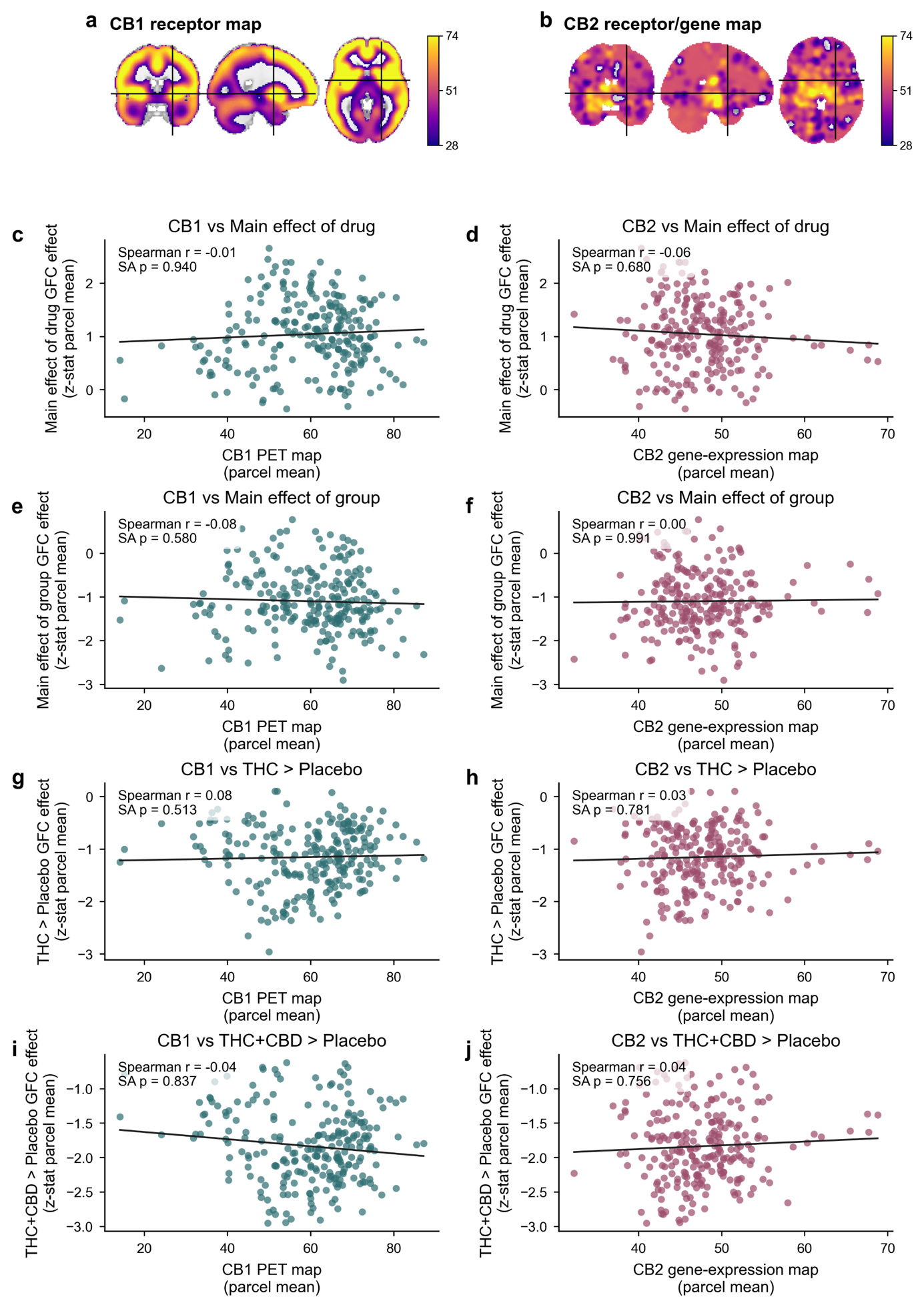

Supplementary figure 7. Spatial correspondence between cannabinoid receptor maps and global functional connectivity effects. A–B, CB1 Positron Emission Tomography derived and CB2 gene-expression derived receptor distribution maps rendered in MNI152 space, slices are x = 24, y = 0, and z = 0 mm. C–J, parcel-level associations between receptor-map values and global functional connectivity (GFC) statistical maps. Points indicate parcels (n=240) and black lines show ordinary least-squares fits for visualisation only. Reported values are Spearman correlations calculates with BrainSMASH spatial-autocorrelation-corrected two-sided p-values: C, CB1 vs main effect of drug, r = −0.011, p = 0.940; D, CB2 vs main effect of drug, r = −0.056, p = 0.680; E, CB1 vs main effect of group, r = −0.085, p = 0.580; F, CB2 vs main effect of group, r = 0.002, p = 0.991; G, CB1 vs THC > Placebo, r = 0.080, p = 0.513; H, CB2 vs THC > Placebo, r = 0.030, p = 0.781; I, CB1 vs THC+CBD > Placebo, r = −0.036, p = 0.837; J, CB2 vs THC+CBD > Placebo, r = 0.045, p = 0.756.

*Network-level analyses*

Measures of ‘network integrity’ (mean within-network connectivity) were extracted from the results of the dual regression and analysed using a mixed-effects 3 (drug condition) x 2 (age group) ANOVA. For the main effect of drug treatment all cortical networks showed significant effects (p<0.05) except the DMN (p=0.074). The sub-cortical (p=0.092) and cerebellum (p=0.063) network also did not show significant effects on this factor. See supplementary tables 1 for a full table of statistical results*.* For the age-group main effect, only the limbic (p=0.034) and frontoparietal (p=0.019) network showed significant effects. There were no significant interactions in any network.

| **Network** | **Effect** | **F** | **df** | **p** |
| --- | --- | --- | --- | --- |
| Visual | Main effect of drug treatment | 7.39 | 2,129 | **0.0009** |
|  | Main effect of age group | 3.45 | 1,129 | 0.066 |
|  | Interaction | 0.06 | 2,129 | 0.94 |
| Somatomotor | Main effect of drug treatment | 3.17 | 2,129 | **0.045** |
|  | Main effect of age group | 2.88 | 1,129 | 0.092 |
|  | Interaction | 0.21 | 2,129 | 0.81 |
| Dorsal Attention | Main effect of drug treatment | 6.09 | 2,129 | **0.003** |
|  | Main effect of age group | 2.72 | 1,129 | 0.10 |
|  | Interaction | 0.41 | 2,129 | 0.66 |
| Ventral Attention | Main effect of drug treatment | 4.13 | 2,129 | **0.018** |
|  | Main effect of age group | 2.95 | 1,129 | 0.088 |
|  | Interaction | 0.26 | 2,129 | 0.77 |
| Limbic | Main effect of drug treatment | 3.22 | 2,129 | **0.043** |
|  | Main effect of age group | 4.56 | 1,129 | **0.035** |
|  | Interaction | 0.15 | 2,129 | 0.86 |
| Frontoparietal | Main effect of drug treatment | 4.09 | 2,129 | **0.019** |
|  | Main effect of age group | 4.09 | 1,129 | **0.045** |
|  | Interaction | 0.17 | 2,129 | 0.85 |
| Default Mode | Main effect of drug treatment | 2.66 | 2,129 | 0.074 |
|  | Main effect of age group | 0.14 | 1,129 | 0.71 |
|  | Interaction | 0.35 | 2,129 | 0.71 |
| Sub-cortical | Main effect of drug treatment | 2.42 | 2,129 | 0.09 |
|  | Main effect of age group | 3.37 | 1,129 | 0.069 |
|  | Interaction | 0.043 | 2,129 | 0.96 |
| Cerebellum | Main effect of drug treatment | 2.83 | 2,129 | 0.063 |
|  | Main effect of age group | 0.51 | 1,129 | 0.48 |
|  | Interaction | 0.15 | 2,129 | 0.86 |

Supplementary table 1. Statistical results from the within-network (network integrity) analyses. Results of a 3 (drug treatment condition) by 2 (age group) mixed-effects ANOVA on each network’s data.

| **Network** | **F** | **df** | **p** |
| --- | --- | --- | --- |
| Visual | 2.16 | 2, 132 | 0.12 |
| Somatomotor | 3.19 | 2, 132 | **0.044** |
| Dorsal attention | 6.09 | 2, 132 | **0.003** |
| Ventral attention | 4.13 | 2, 132 | **0.018** |
| Limbic | 3.17 | 2, 132 | **0.045** |
| Frontoparietal | 4.05 | 2, 132 | **0.019** |
| Default mode | 2.68 | 2, 132 | 0.072 |
| Sub-cortical | 2.42 | 2, 132 | 0.092 |
| Cerebellum | 2.87 | 2, 132 | 0.060 |

Supplementary table 2. One-way ANOVA results of the three drug treatment conditions, after collapsing across the two age groups.

| **Network** | **Effect** | **t** | **df** | **p** | **η^2^_p_** |
| --- | --- | --- | --- | --- | --- |
| Visual | Placebo vs. THC | 1.349 | 44 | 0.18 | 0.039 |
|  | Placebo vs. THC+CBD | 2.95 | 44 | **0.0051** | 0.165 |
|  | THC vs. THC+CBD | 1.87 | 44 | 0.069 | 0.073 |
| Somatomotor | Placebo vs. THC | 3.03 | 44 | **0.0041** | 0.172 |
|  | Placebo vs. THC+CBD | 3.74 | 44 | **0.0005** | 0.241 |
|  | THC vs. THC+CBD | 1.64 | 44 | 0.108 | 0.057 |
| Dorsal Attention | Placebo vs. THC | 3.25 | 44 | **0.002** | 0.194 |
|  | Placebo vs. THC+CBD | 3.91 | 44 | **0.0003** | 0.257 |
|  | THC vs. THC+CBD | 1.35 | 44 | 0.18 | 0.039 |
| Ventral Attention | Placebo vs. THC | 2.62 | 44 | **0.012** | 0.135 |
|  | Placebo vs. THC+CBD | 3.24 | 44 | **0.0023** | 0.192 |
|  | THC vs. THC+CBD | 1.32 | 44 | 0.19 | 0.038 |
| Limbic | Placebo vs. THC | 1.82 | 44 | 0.075 | 0.069 |
|  | Placebo vs. THC+CBD | 2.99 | 44 | **0.0045** | 0.169 |
|  | THC vs. THC+CBD | 1.76 | 44 | 0.086 | 0.065 |
| Frontoparietal | Placebo vs. THC | 2.66 | 44 | **0.011** | 0.139 |
|  | Placebo vs. THC+CBD | 3.35 | 44 | **0.0017** | 0.203 |
|  | THC vs. THC+CBD | 1.73 | 44 | 0.09 | 0.064 |
| Default Mode | Placebo vs. THC | 1.91 | 44 | 0.061 | 0.077 |
|  | Placebo vs. THC+CBD | 2.63 | 44 | **0.012** | 0.135 |
|  | THC vs. THC+CBD | 1.63 | 44 | 0.11 | 0.057 |
| Sub-cortical | Placebo vs. THC | 1.85 | 44 | 0.071 | 0.072 |
|  | Placebo vs. THC+CBD | 2.82 | 44 | **0.007** | 0.154 |
|  | THC vs. THC+CBD | 1.57 | 44 | 0.122 | 0.053 |
| Cerebellum | Placebo vs. THC | 1.51 | 44 | 0.136 | 0.049 |
|  | Placebo vs. THC+CBD | 2.68 | 44 | **0.010** | 0.141 |
|  | THC vs. THC+CBD | 2.19 | 44 | **0.034** | 0.098 |

Supplementary table 3. Paired t-test results from the plots shown in figure 3 in the main manuscript, comparing the three drug conditions, after collapsing across the two age groups.

*Between-network connectivity*

Mean between network connectivity (ages pooled) is shown in supplementary figure 8. There were some significant between-groups (age) effects in these analyses. *Post hoc* comparisons of the two age groups in each treatment condition showed significant (FDR-corrected) differences between adolescents and adults in the THC condition in connectivity between the visual network and the sub-cortical and cerebellum networks (see supplementary figure 9). Comparison of the two groups averaging across the three drug conditions also showed significant (FDR-corrected) effects across a number of network pairs, with adolescents showing lower between-network connectivity than adults (see supplementary figure 10).

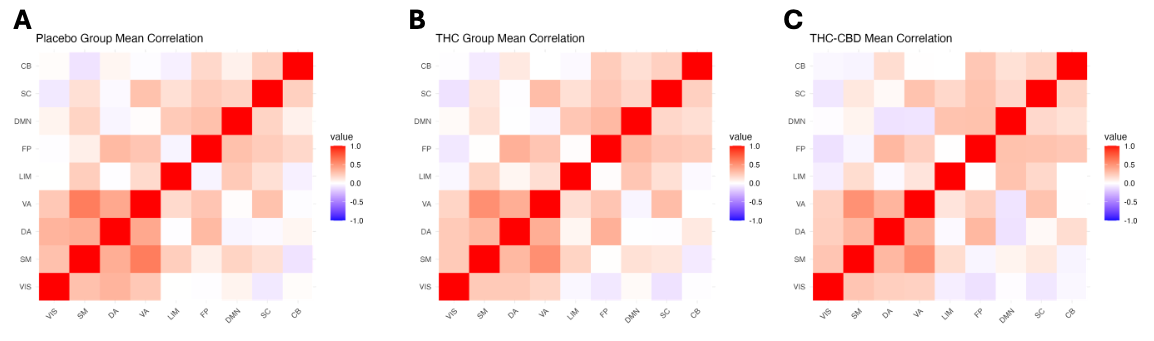

Supplementary figure 8. Mean correlation matrices from the between-network connectivity analyses for the three drug conditions: Placebo (A), THC (B) and THC+CBD (C).

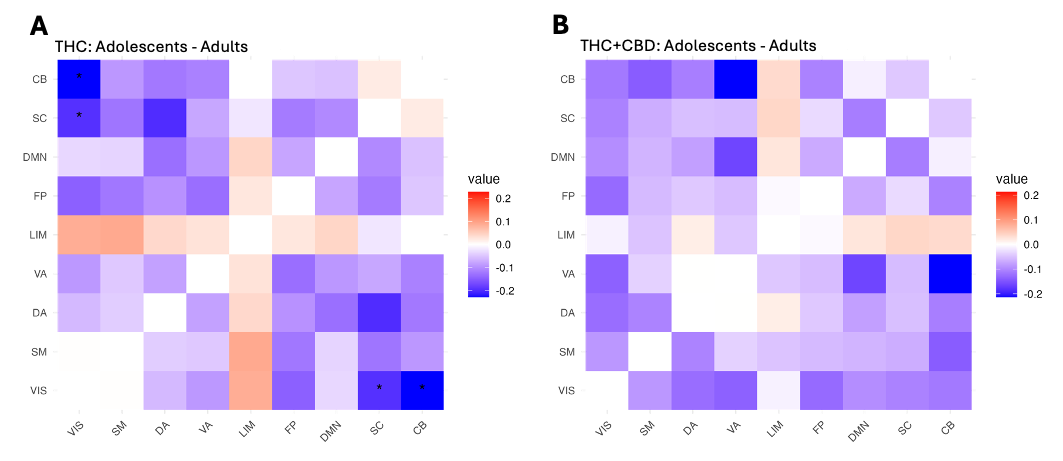

Supplementary figure 9. Correlation matrices from the between-network connectivity analyses comparing the two groups (adults vs. adolescents) in each active drug condition. Significant differences (* p < 0.05) were seen in the THC treatment in connectivity between the cerebellum and sub-cortical networks, with the visual network.

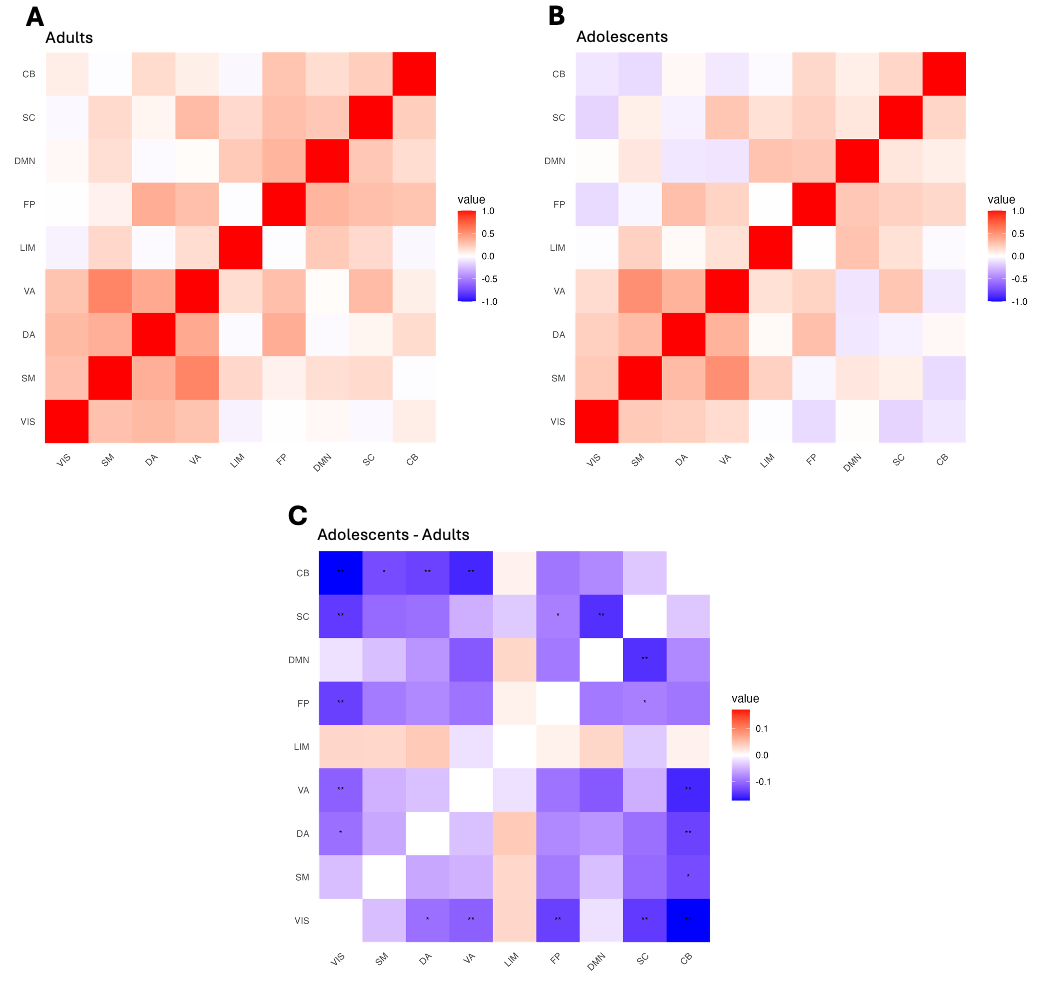

Supplementary figure 10. Correlation matrices from the between-network connectivity analyses comparing the two groups (adults vs. adolescents). Mean correlation matrices for adults (A) and adolescents (B). The difference between the two groups is shown in panel C, with stars denoting statistically significant differences (* p < 0.05, ** p < 0.01, FDR corrected).

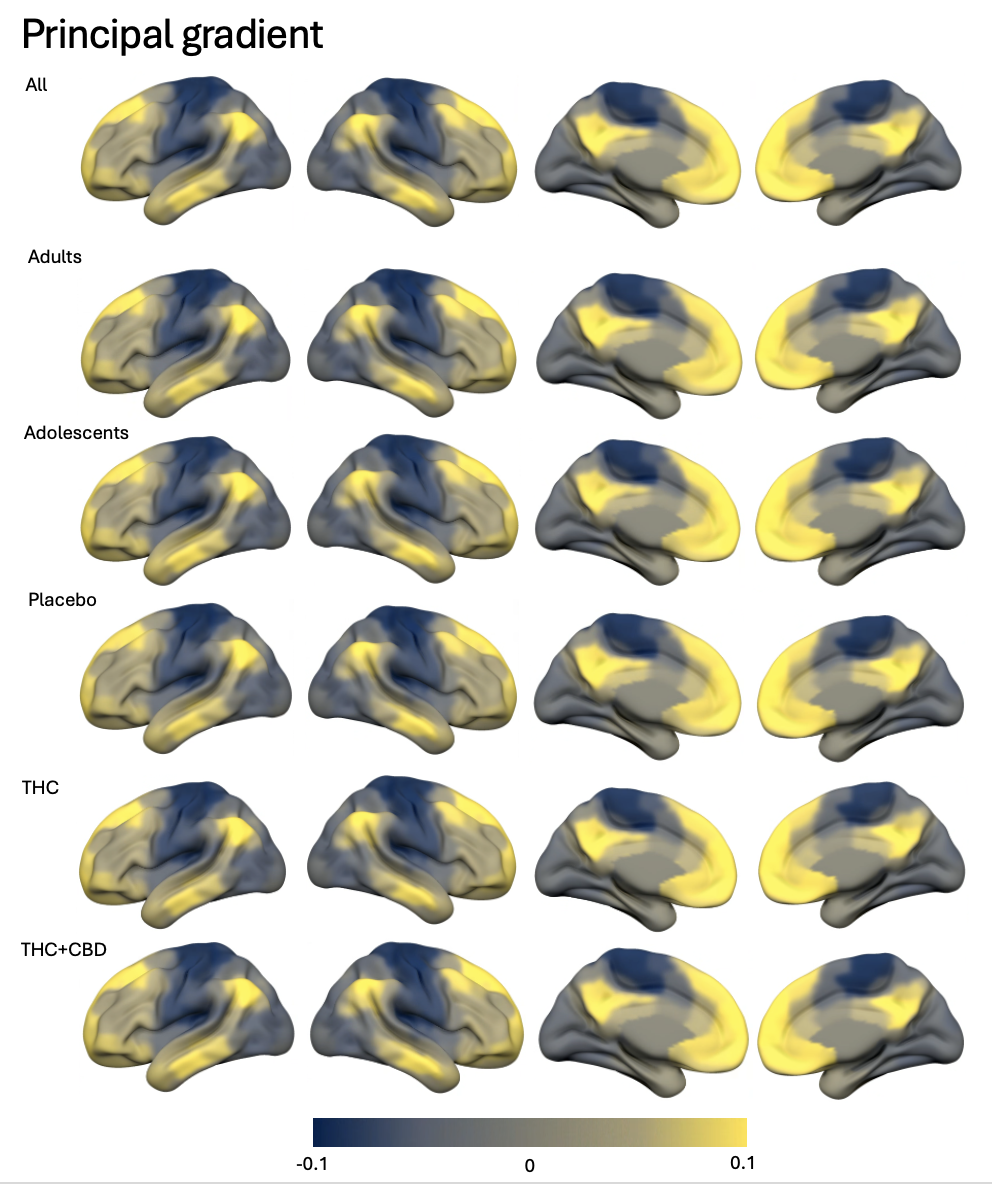

Supplementary figure 11. The principal cortical gradient across all subjects/treatments/groups. Top row: All subjects/treatments/groups. Second row: Adult subjects only. Third row: Adolescent subjects only. Fourth row: Placebo scans only. Fifth row: THC scans only. Sixth row: THC+CBD scans only.

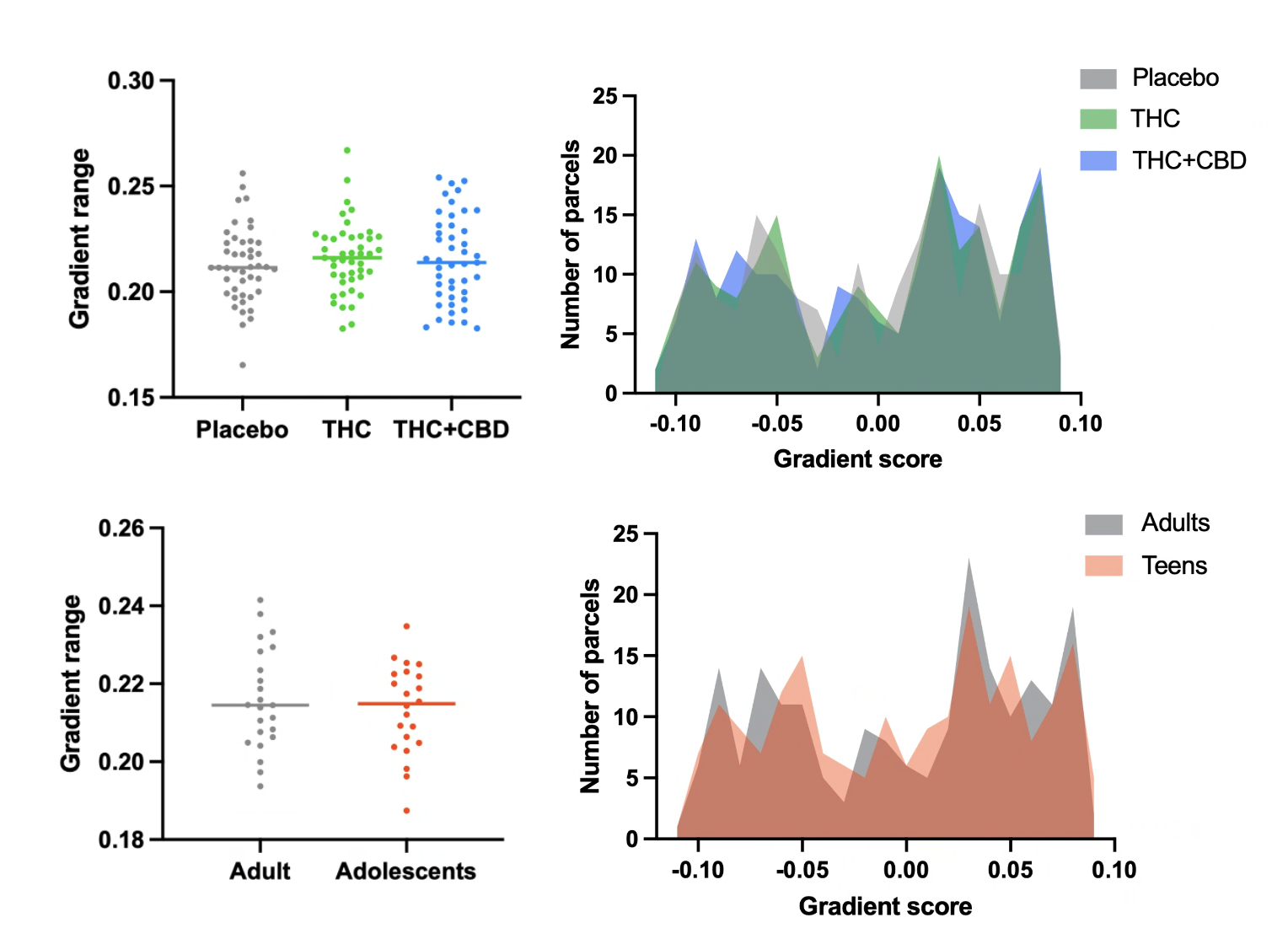

Supplementary figure 12. Plots of gradient range (left column) and frequency distribution (right column) for the principal cortical gradient in the three drug conditions (top row) and the two age groups (bottom row).

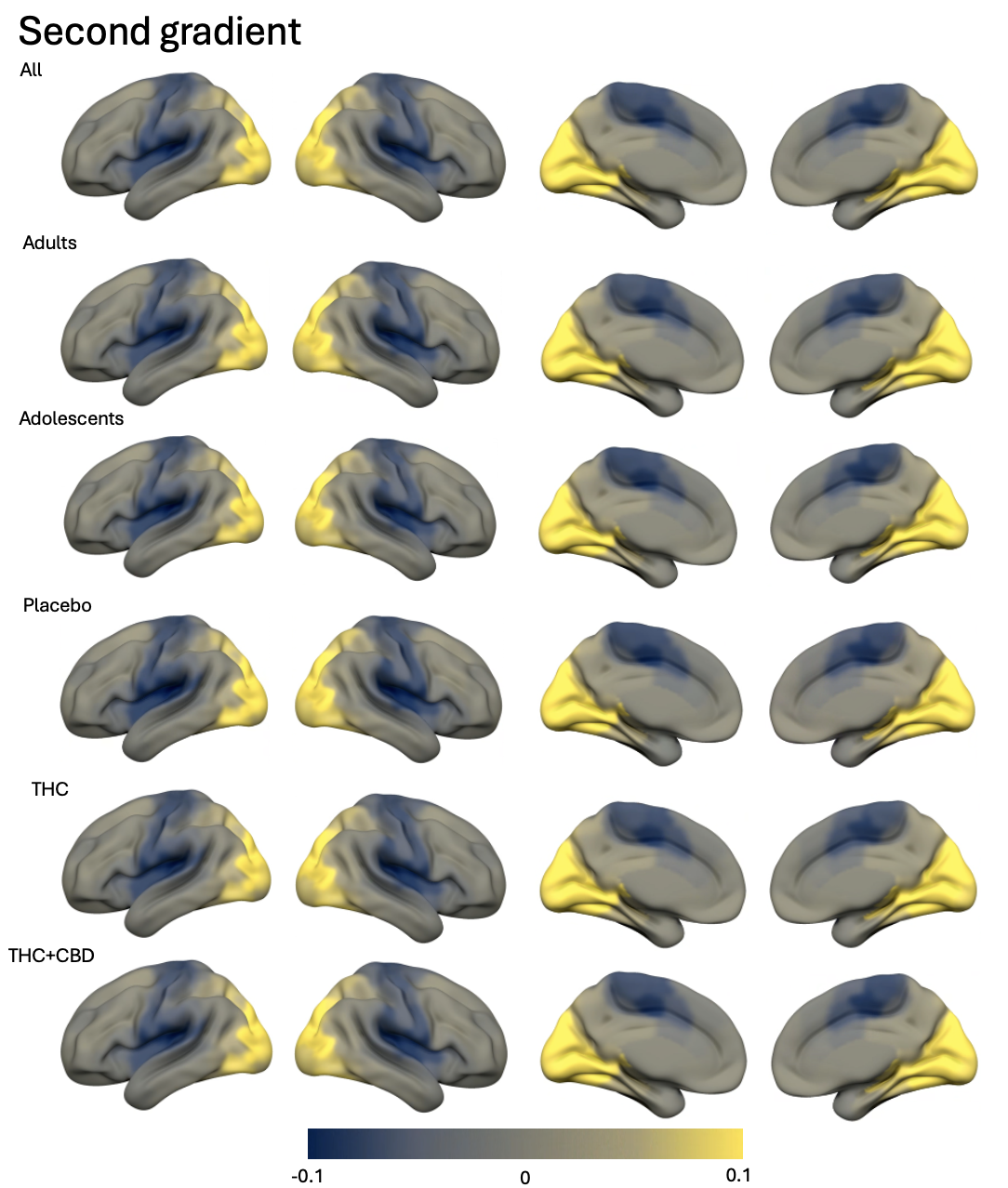

Supplementary figure 13. The second cortical gradient across all subjects/treatments/groups. Top row: All subjects/treatments/groups. Second row: Adult subjects only. Third row: Adolescent subjects only. Fourth row: Placebo scans only. Fifth row: THC scans only. Sixth row: THC+CBD scans only.

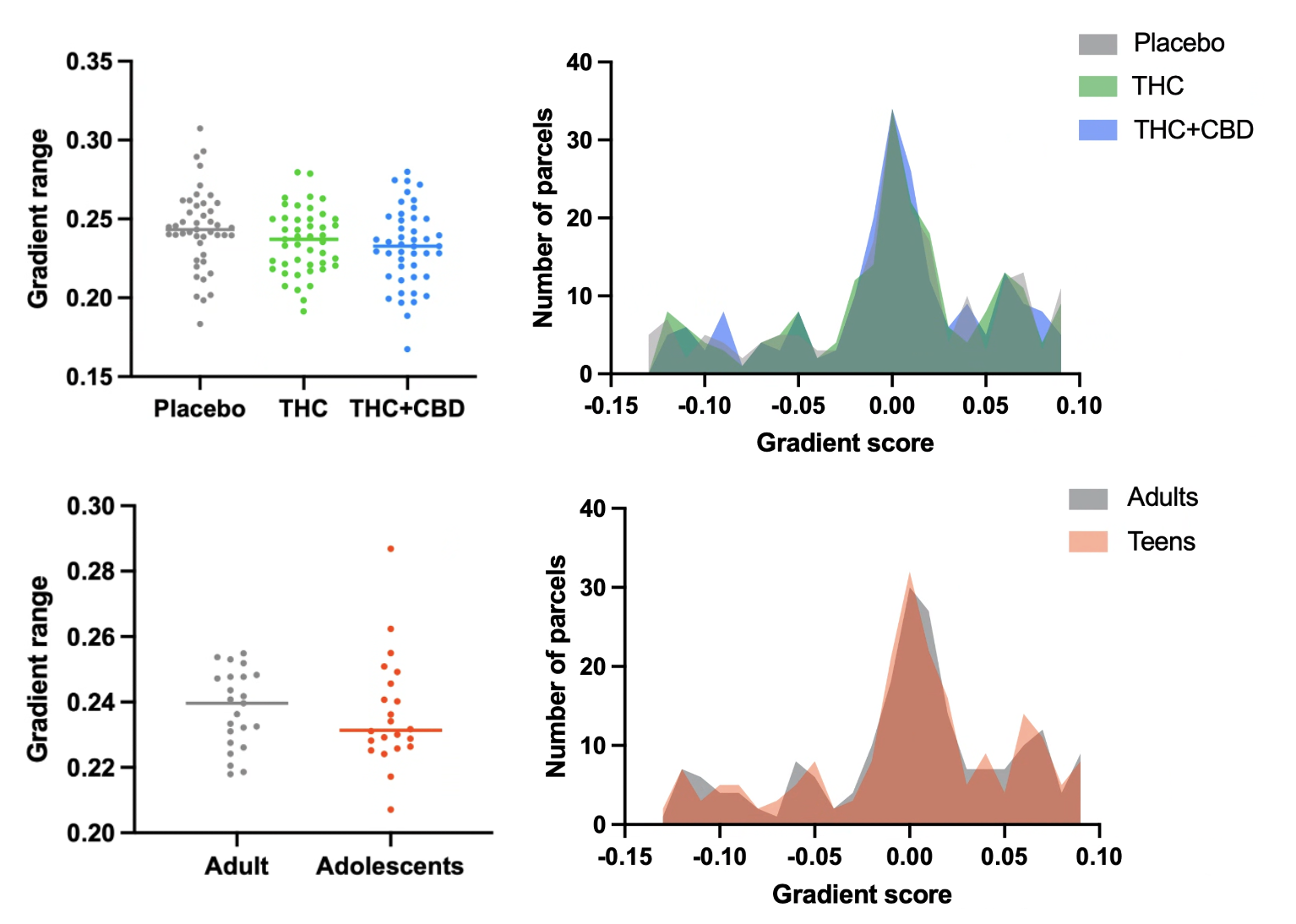

Supplementary figure 14. Plots of gradient range (left column) and frequency distribution (right column) for the second cortical gradient in the three drug conditions (top row) and the two age groups (bottom row).

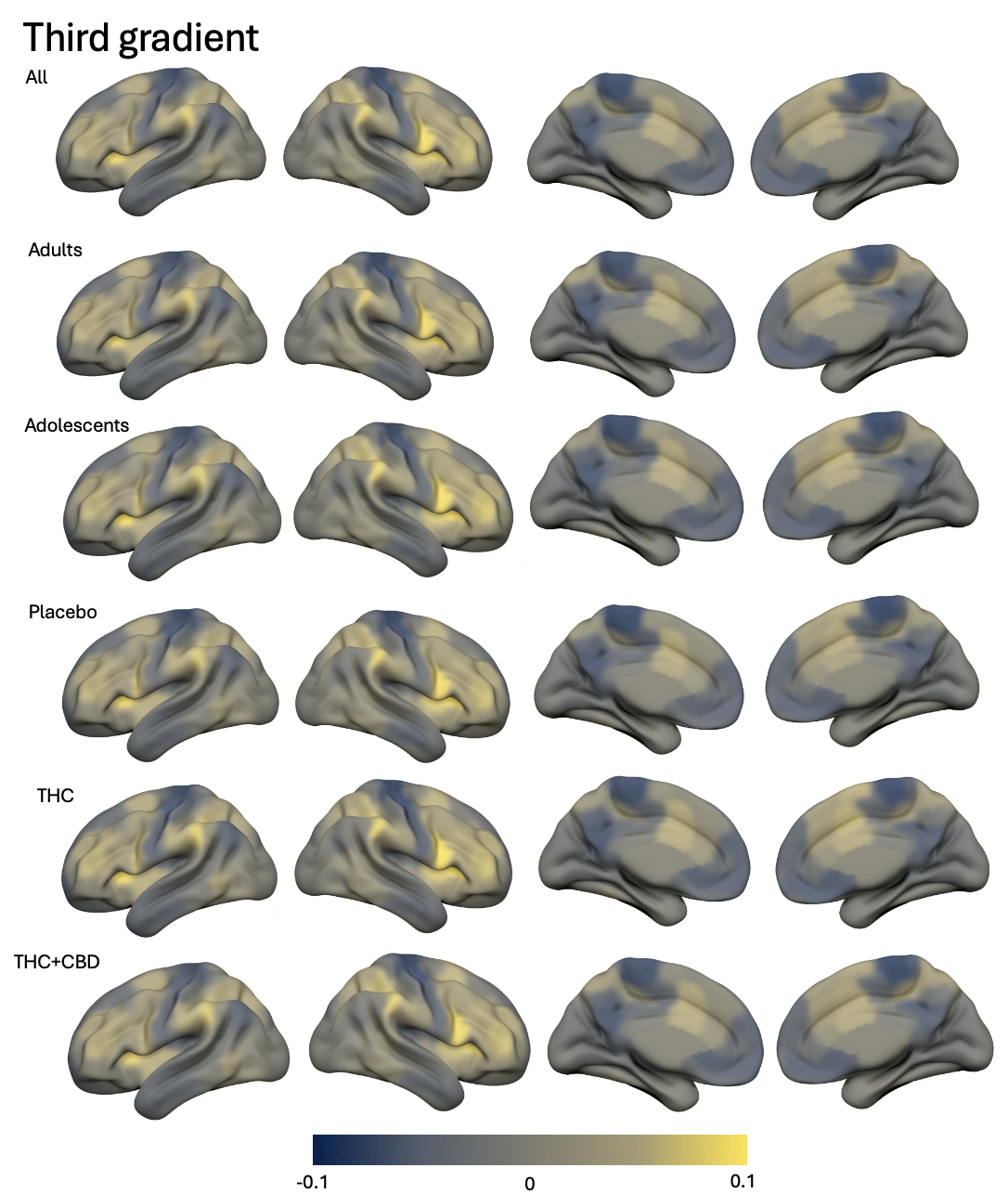

Supplementary figure 15. The third cortical gradient across all subjects/treatments/groups. Top row: All subjects/treatments/groups. Second row: Adult subjects only. Third row: Adolescent subjects only. Fourth row: Placebo scans only. Fifth row: THC scans only. Sixth row: THC+CBD scans only.

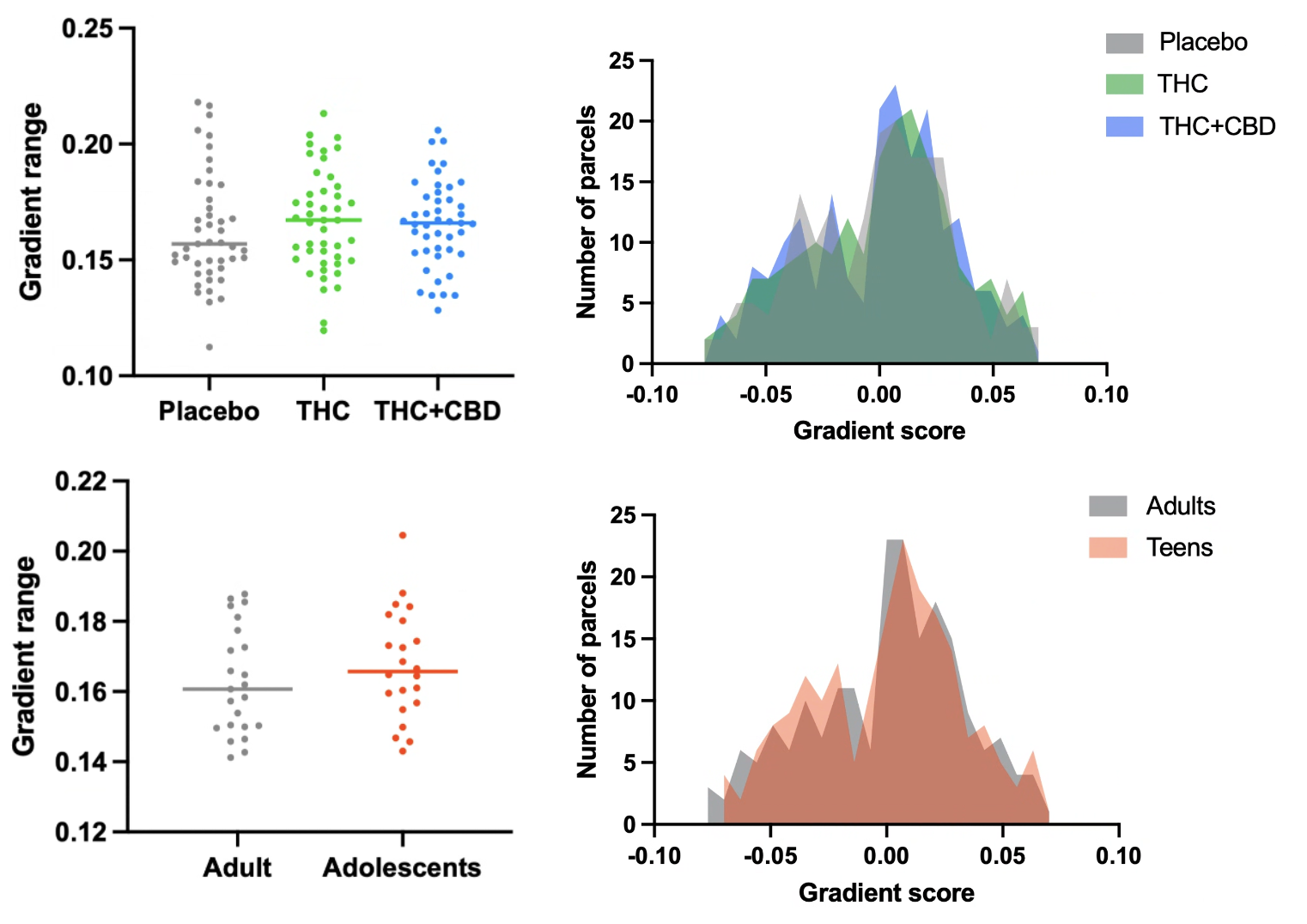

Supplementary figure 16. Plots of gradient range (left column) and frequency distribution (right column) for the second cortical gradient in the three drug conditions (top row) and the two age groups (bottom row).

|  | **Plasma THC** | | | **Subjective effects** | | |
| --- | --- | --- | --- | --- | --- | --- |
|  | r | df | p | r | df | p |
| **GFC** | 0.222 | 43 | 0.143 | -0.069 | 43 | 0.652 |
| **Modularity** | -0.270 | 43 | 0.073 | 0.162 | 43 | 0.287 |

Supplementary table 4. Correlation results between brain measures and PK/PD measures for the THC drug condition.

|  | **Plasma THC** | | | **Subjective effects** | | |
| --- | --- | --- | --- | --- | --- | --- |
|  | r | df | p | r | df | p |
| **GFC** | -0.082 | 40 | 0.604 | 0.045 | 43 | 0.769 |
| **Modularity** | 0.014 | 43 | 0.929 | 0.011 | 43 | 0.944 |

Supplementary table 5. Correlation results between brain measures and PK/PD measures for the THC+CBD drug condition.
